# Selective correspondence between brain transcriptional patterns and plasma proteomics in Alzheimer’s disease

**DOI:** 10.64898/2026.11.25.769275

**Authors:** Charles Zheng, Manu Shivakumar, Yonghyun Nam, Li Shen, Dokyoon Kim

**Author notes:** Correspondence: Dokyoon Kim, Department of Biostatistics, Epidemiology and Informatics, University of Pennsylvania, Philadelphia, PA, USA.

## Abstract

**INTRODUCTION:** It remains unclear to what extent Alzheimer’s disease (AD)-associated brain transcriptional changes are reflected in plasma proteomics. We examined whether brain RNA effects could guide the selection of plasma proteins and whether such selection improves their relevance to AD neuropathology.

**METHODS:** Using PsychAD brain transcriptomic data from six cell-types and plasma proteomic data from 4,265 participants across seven Global Neurodegeneration Proteomics Consortium (GNPC) cohorts, we optimized RNA–plasma AD-effect correlations under two selection approaches and selected panel configurations through five-fold cross-validation. We evaluated correspondence in held-out participants, across plasma cohorts and AD RNA references, and against RNA effects associated with neuropathology, cognition and Parkinson’s disease (PD).

**RESULTS:** While correlations across the RNA-matched proteome ranged from −0.030 to 0.014, 36 optimized panels achieved held-out correlations of 0.515–0.964. All exceeded conventional plasma-ranked sets (Δ*ρ* = 0.36–1.15) and median correlations of AD-effect-matched random sets (Δ*ρ* = 0.49–1.11). A 10-protein inhibitory-neuron configuration retained positive correspondence across all seven leave-one-cohort-out evaluations (median *ρ* = 0.721). For microglia, astrocytes and oligodendrocytes, up to 16/18, 14/18 and 15/18 panel–phenotype comparisons per approach, respectively, had positive pointwise 95% confidence intervals and exceeded AD-effect-matched random backgrounds after multiple-testing correction. Select astrocyte, oligodendrocyte and inhibitory-neuron panels preferentially corresponded to AD over both PD regional references in aggregate comparisons (*q* < 0.05).

**DISCUSSION:** Brain-informed nomination provides a complementary perspective for circulating biomarker nomination and may help prioritize biomarkers for clinical validation in neuropathological assessment and differential diagnosis, linking peripheral measurements to cell-type-associated molecular changes.

## 1 Introduction

Blood-based biomarkers offer opportunities to improve the accessibility of Alzheimer’s disease (AD) diagnosis, assessment of neuropathology and monitoring of disease progression and treatment responses. Advances in high-throughput proteomic profiling technologies, such as the aptamer-based SomaScan platform, have enabled the simultaneous measurement of thousands of proteins in plasma and cerebrospinal fluid (CSF) [1, 2]. While plasma phosphorylated tau 217 (p-tau217) has shown strong diagnostic performance for AD pathology, large-scale proteomic studies have also identified additional proteins associated with AD that are implicated in lipid metabolism, immune responses and synaptic function [3–5]. Plasma proteomic models have also demonstrated potential for differentiating AD from other neurodegenerative diseases and characterizing coexisting neuropathologies [6, 7]. Furthermore, changes in circulating proteins during lecanemab treatment have been associated with clinical and imaging measures [8]. For many AD-associated plasma proteins, however, it remains unclear how their abundance changes relate to disease-associated molecular responses in the brain. Understanding this relationship could inform the nomination of circulating biomarkers for assessing the biological processes underlying AD.

Single-nucleus RNA sequencing (snRNA-seq) studies of postmortem AD brains have identified distinct transcriptional responses across neuronal and glial cell-types [9, 10], providing molecular information at a cellular resolution unavailable from conventional plasma proteomics. Previous studies have examined AD-associated proteomic changes across brain tissue, CSF and plasma and incorporated central nervous system molecular information into peripheral biomarker discovery [11–14]. Afshar et al. found that many circulating proteins associated with AD neuropathology were weakly correlated with the abundance of their corresponding proteins in paired brain tissue [5]. Thus, plasma associations with neuropathology do not necessarily imply correspondence with disease-associated molecular changes in the brain. The extent to which circulating proteins collectively preserve transcriptional patterns associated with individual brain cell-types remains poorly understood. Incorporating such patterns into plasma protein selection could help prioritize biomarkers relevant to distinct cellular responses to AD, complementing conventional selection based on clinical or pathological associations.

In this study, we examined whether subsets of circulating proteins could preserve the relative pattern of AD-associated transcriptional changes across six brain cell-types. Using snRNA-seq data from the PsychAD collection and plasma proteomic data from seven cohorts of the Global Neurodegeneration Proteomics Consortium (GNPC) [2, 15], we developed two approaches incorporating brain transcriptional information into protein nomination. We evaluated the resulting panels in held-out plasma participants, against conventional plasma protein selection and association-matched random sets, and across plasma cohorts and alternative brain RNA references. We further characterized recurrently nominated proteins using brain RNA effects, paired CSF and plasma measurements, and published protein associations with neuropathology and cognition [5]. To examine the biological relevance of the selected panels, we evaluated their correspondence with neuropathology- and cognition-associated transcriptional patterns from ROSMAP [10] and compared their correspondence with AD- and Parkinson’s disease (PD)-associated RNA effects [16]. Together, these analyses examined whether brain-informed protein nomination could provide a complementary basis for identifying circulating biomarker candidates relevant to neuropathological assessment and disease differentiation.

## 2 Methods

### 2.1 Study design and cohorts studied

Single-nucleus RNA sequencing (snRNA-seq) data from postmortem dorsolateral prefrontal cortex were obtained from the PsychAD collection on CELLxGENE [15]. We estimated the brain RNA effects in six cell-types: astrocytes, excitatory neurons, inhibitory neurons, microglia, oligodendrocytes and oligodendrocyte precursor cells (OPCs), in the Mount Sinai NIH Brain Bank and Tissue Repository (MSSM; 1,042 profiled samples) and evaluated their directions in the Rush Alzheimer’s Disease Center (RADC; 152 profiled samples). After filtering, 509 MSSM and 62 RADC donors were retained in at least one cell-type (cell-type-specific counts in Supplementary Table S1; Supplementary Methods S1).

Plasma proteomics (SomaScan) and harmonized clinical records were obtained from the Global Neurodegeneration Proteomics Consortium (GNPC) through AD Workbench [2]. We retained 4,265 participants across seven anonymized cohorts (A, C, G, I, J, Q and R). Paired cerebrospinal fluid (CSF) and plasma proteomics were also available for cohort Q. As brain and plasma measurements were from different individuals, we compared AD effects across gene-protein pairs (Figure 1a-c).

**Figure 1.**
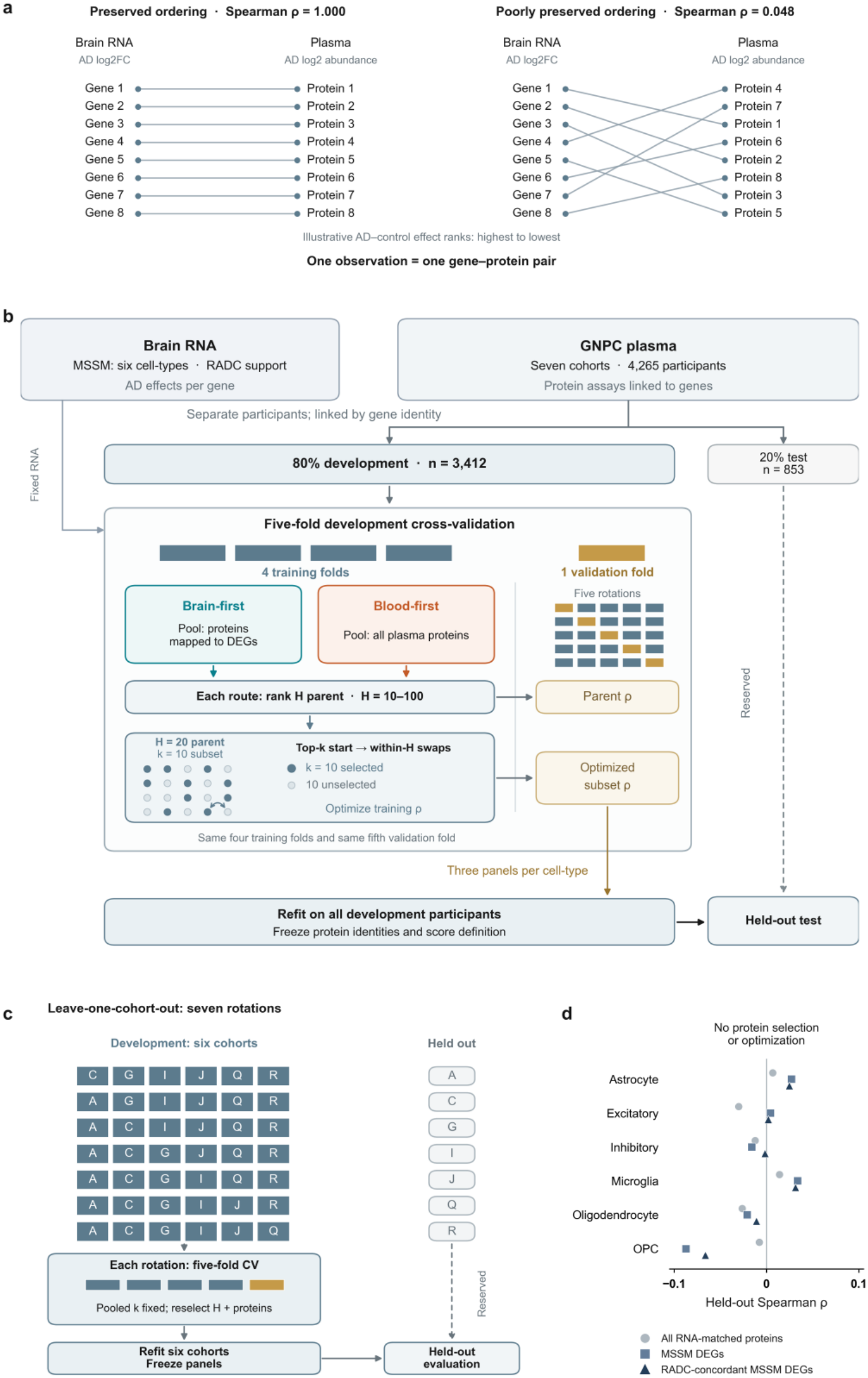
Study design and RNA–plasma correspondence before protein subset selection. (a) Illustration of high (left) and low (right) agreement between the ranks of AD-associated RNA and plasma protein effects. Each observation is a gene–protein pair, not a participant. (b) Pooled discovery and evaluation using brain-first (BF) and blood-first (PF) selection, where *H* denotes parent size and *k* denotes subset size. (c) Leave-one-cohort-out (LOCO) analysis, retaining the pooled-nominated *k* values but reselecting *H* and protein membership. (d) Held-out Spearman correlations across all eligible RNA-matched proteins, MSSM DEGs and MSSM DEGs with same-direction RADC effects, before subset optimization. Random-mapping tests permuted RNA–protein assignments without repeating protein selection. Supplementary Data 1.

MSSM RNA effects were used for protein nomination and optimization, with RADC effects providing directional support for brain-first eligibility. After selection, we evaluated the same protein panels against published RNA effects associated with AD, neuropathology and cognition from the Religious Orders Study and Rush Memory and Aging Project (ROSMAP) [10]. We also examined RNA effects associated with Parkinson’s disease (PD) estimated from Menon et al.’s data and, as an exploratory analysis, published effects associated with sporadic amyotrophic lateral sclerosis (ALS) and frontotemporal lobar degeneration (FTLD) from Pineda et al. [16, 17].

### 2.2 Brain differential expression analysis and RNA-to-protein mapping

Within each PsychAD cohort and cell-type, we retained nuclei with > 500 unique molecular identifiers and < 5% mitochondrial counts and summed their gene counts by donor to obtain pseudobulk profiles. Donors were at least 60 years old, had recorded sex and contributed at least 50 retained nuclei of the corresponding cell-type. Low-expression genes were excluded using edgeR’s filterByExpr, and the remaining counts were TMM normalized (trimmed mean of M-values) [18]. edgeR was used to estimate the differential expression log2 fold change (log2FC) for each gene within each cell-type, denoted as *a*_*g*_, adjusting for age group, sex and ancestry [19]. P-values were adjusted using the Benjamini–Hochberg (BH) procedure within each cohort and cell-type [20].

RNA effects were mapped to SomaScan assays by gene symbol, retaining one assay per gene based on technical reproducibility in the training population (Supplementary Methods S2). Assay selection was performed separately for each training partition and cell-type, with the resulting gene–assay mapping shared between the two protein selection approaches and held fixed during evaluation.

### 2.3 Plasma differential abundance and participant partitioning

Participants required a QC-passing EDTA-plasma sample and recorded age, sex and plate information. Participants marked by GNPC as positive for PD, FTD or ALS were excluded. AD cases were defined as participants positive for AD and negative for MCI/SCI; controls were negative for both AD and MCI/SCI. The earliest eligible visit for each participant was retained. Participants were assigned to an 80% development (*n* = 3,412) and a 20% test (*n* = 853) population using seed 925, stratified by cohort and diagnosis. Five development folds were assigned using the same strata.

Within each training or evaluation population, we regressed the log2 abundance of each protein on AD status, age, sex, cohort and cohort-specific plate to obtain the per-gene AD effect. The AD effect was used to calculate Spearman’s RNA-plasma correlation. For parent and subset selection, plasma AD effects were standardized by dividing them by the corresponding protein abundance standard deviation (SD) in the training population. Additional details are described in Supplementary Methods S3.

### 2.4 Parent and subset selection for RNA-plasma correspondence

We implemented two approaches to construct parent sets for RNA–plasma correspondence optimization. The brain-first (BF) approach restricted candidates to proteins encoded by differentially expressed genes in MSSM (*q* < 0.05) with directionally concordant RNA effects in RADC, ranking proteins by their standardized plasma AD effects oriented to the direction of the RNA effects. The blood-first (PF) approach ranked all RNA-matched proteins by their absolute standardized plasma AD effects. We examined parent sizes (*H*) of 10–100 and subset sizes (*k*) of 10–*H* in increments of ten. Under both approaches, starting subsets comprised the *k* proteins with the highest RNA-oriented standardized plasma AD effects.

To retain the collective AD association of the selected proteins, we calculated a signed panel score by averaging standardized protein abundances oriented to the direction of their RNA effects and scaling the score to its SD among training controls. The panel AD effect (*D*) was estimated using the same regression covariates as individual protein AD effects.

We iteratively exchanged the *k* selected proteins with proteins in the *H* parent that were not in the subset to maximize training RNA-plasma correspondence while constraining reductions in *D*. Searches terminated when no further eligible exchange improved correspondence (Supplementary Methods S4).

### 2.5 Cross-validation and held-out evaluation

For each approach, cell-type and *H*/*k*, assay selection, ranking and optimization used four development folds, and the resulting panel was evaluated in the fifth. Configurations required supported results in all five rotations and positive mean validation *D*. For each distinct *k*, we selected the *H* yielding the highest mean validation *ρ* across the five rotations and subsequently nominated the three *k* values with the highest mean validation correlations. In the pooled analysis, six cell-types, two approaches and three subset sizes resulted in 36 panel nominations; to enable comparisons between approaches, additional matched-*k* configurations had separately selected *H* and were excluded from primary counts and nomination frequencies.

For each nominated configuration, we repeated protein selection using the entire development population and held assay identities, protein membership and score parameters fixed during test-population evaluation. We reported *ρ*, directional agreement between RNA and plasma effects, and *D*. Pointwise 95% CIs were obtained from 1,999 participant-bootstrap resamples stratified by cohort and diagnosis, shared across proteins, panels and RNA references. Plasma effects were re-estimated in each resample while holding RNA effects and discovery parameters fixed; the CIs therefore reflect sampling uncertainty in only the plasma population. Significance of *D* was assessed using two-sided *t*-tests with HC3 robust standard errors [21] and BH correction across the 36 nominated panels (Supplementary Methods S5).

### 2.6 Unselected correspondence and competitive benchmarks

Before selection, correspondence was measured across three nested protein populations: all proteins mapped to a MSSM gene, proteins mapped to MSSM DEGs, and proteins mapped to MSSM DEGs with same-direction RADC effects (Figure 1d). Within each population, 9,999 permutations reassigned fixed RNA effects to random protein identities. Upper-tail permutation tests were conducted for *ρ* and directional agreement in the development and test populations separately, with BH correction across the six cell-types within each comparison (Supplementary Methods S6).

Frozen panels were compared with uniformly sampled size-matched sets, random sets additionally matched for development plasma AD-association strength, and the top *k* proteins by absolute standardized development plasma AD effect. To ensure comparability, we also optimized blood-first parents at the same *H* and *k* as the nominated panels. Random benchmarks used 9,999 draws, matched for absolute AD effect. The primary random-panel comparisons sampled from the broad RNA-matched protein population, and a sensitivity analysis restricted sampling to proteins matched to MSSM DEGs. Upper-tail p-values [22] were BH-corrected separately by approach, protein population, comparator and nomination role (Supplementary Methods S6).

### 2.7 Evaluation against alternative brain RNA references

To examine the generalizability of the observed correspondence, we recalculated *ρ* using the published ROSMAP snRNA-seq effects for group 4 (pathological AD with AD dementia) versus group 1 (no pathological AD and no cognitive impairment) from Mathys et al. [10]. Coverage was calculated relative to the size of the frozen panel. Paired differences used shared participant-bootstrap draws. To summarize agreement across panels, we calculated Spearman’s correlation between the MSSM- and ROSMAP-based correlations across the 18 panels for each approach (Figure 2C).

**Figure 2.**
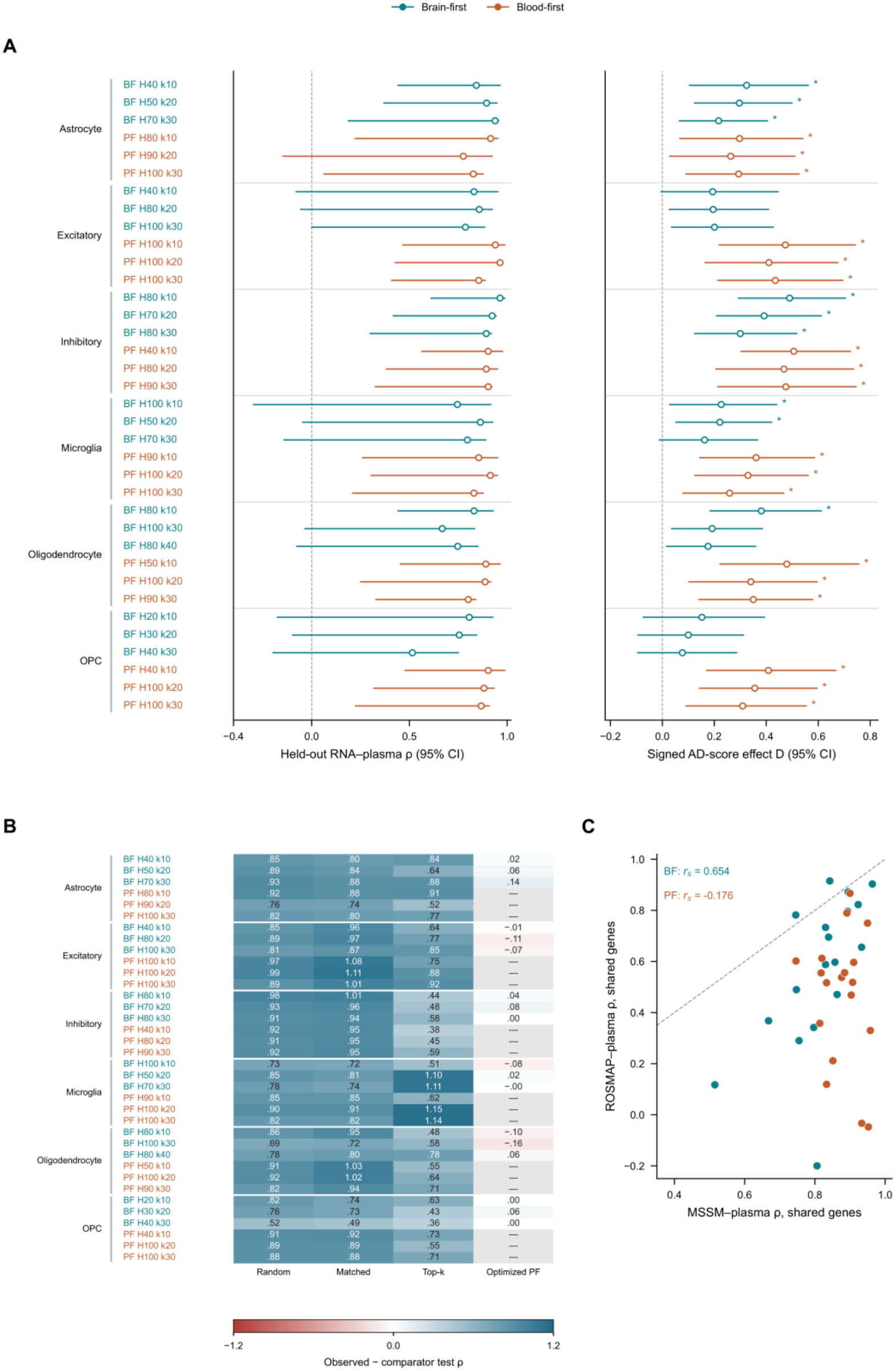
Selected protein subsets retain RNA-plasma correspondence in held-out samples. (A) Held-out Spearman correlations (*ρ*, left) and AD-associated differences in the signed panel score (*D*, right; development-control SD units) for the 36 nominated panels. Error bars denote pointwise 95% participant-bootstrap confidence intervals; asterisks denote BH-adjusted *q* < 0.05 for the AD-score association tests. (B) Differences in held-out *ρ* between nominated panels and four comparators: size-matched random sets, random sets matched for absolute standardized development plasma AD effects, plasma top-*k* sets ranked by the same effects, and blood-first panels optimized at the same *H*/*k*. Blue and red denote positive and negative differences, respectively; random comparators are represented by their medians. The random sets were not optimized. (C) MSSM- and ROSMAP-based correlations calculated on shared panel genes. The diagonal denotes equal correlations; *r*_s_ denotes the across-panel Spearman correlation within each approach. Teal and orange denote brain-first and blood-first, respectively. Supplementary Data 2.

We further assessed cell-type specificity by evaluating *ρ* for each protein panel against all eligible cell-type RNA signatures, and the specificity margin was defined as the nominated cell-type’s *ρ* minus the highest *ρ* among the other five cell-types (Supplementary Methods S7).

### 2.8 Leave-one-cohort-out evaluation and comparative protein nomination

In each of seven leave-one-cohort-out (LOCO) rotations, we held out one GNPC cohort and repeated assay selection, five-fold cross-validation and refitting in the other six (Figure 1c). Subset sizes (*k*) were inherited from the nominated *k* in the pooled analysis, whereas *H* and membership were reselected, allowing panel membership to vary across rotations. CIs were calculated using the same participant-bootstrap procedure, and p-values for *D* were BH-corrected across the 252 cohort-panel configurations.

We examined which proteins were repeatedly nominated across LOCO rotations and whether they would also have been selected based on plasma AD associations alone. For each approach, we calculated nomination frequencies across 126 configurations (seven rotations, six cell-types and three subset sizes) for the conventional plasma top-*k*, starting and optimized subsets. Among the 234 genes represented in the pooled primary panels, we identified the ten most frequently nominated after optimization under each approach. Overlap resulted in 16 proteins, which were ordered by combined nomination frequency (Figure 3B; Supplementary Methods S8).

**Figure 3.**
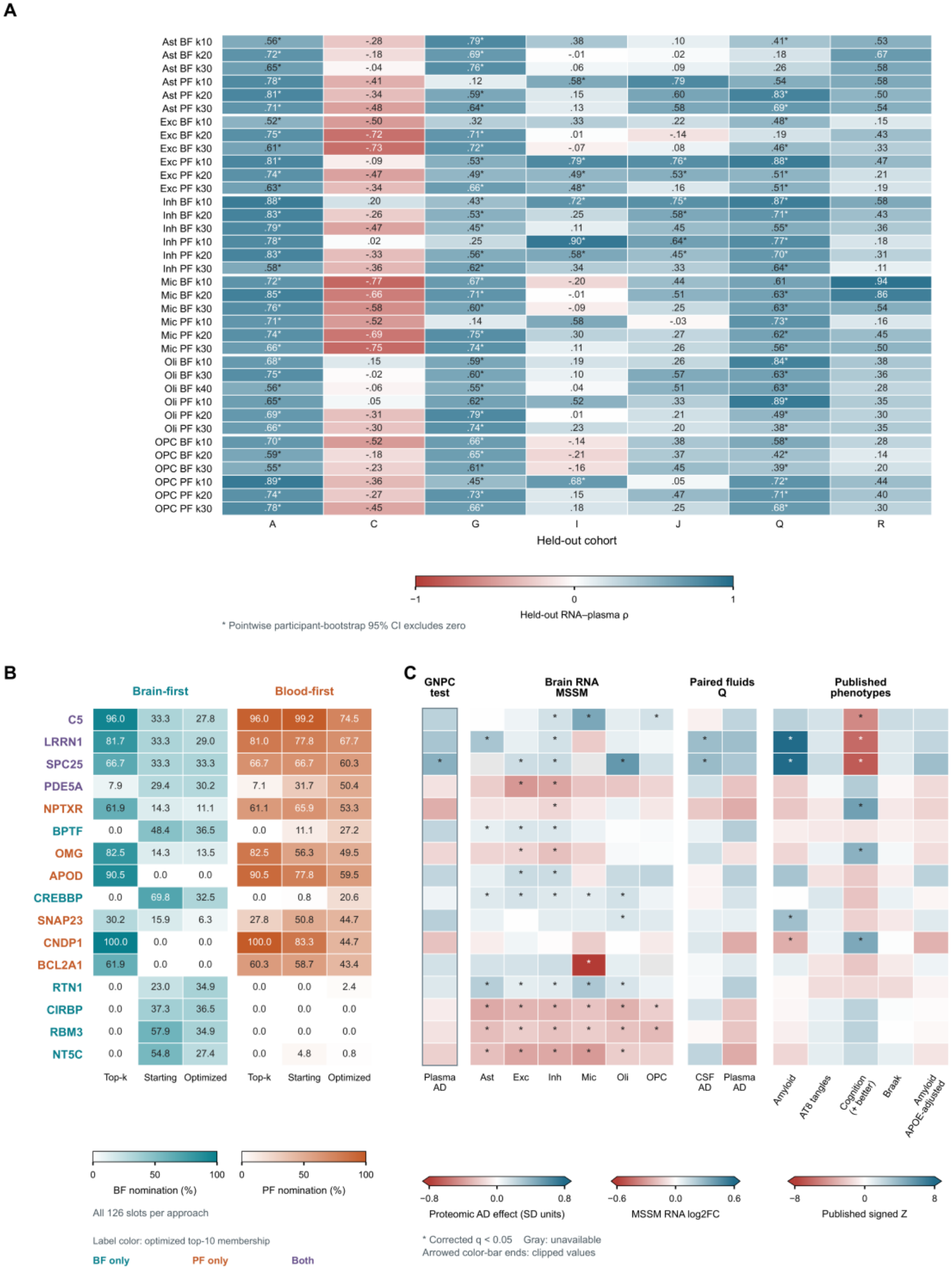
Cross-cohort correspondence, comparative protein nomination and molecular characterization. (A) Held-out *ρ* across seven LOCO rotations; blue and red denote positive and negative correlations, respectively. Asterisks denote pointwise 95% participant-bootstrap confidence intervals excluding zero. (B) Plasma top-*k*, starting and optimized nomination frequencies for the union of the optimized top-ten lists per approach, among the pooled-nominated proteins. Frequencies use 126 slots per approach with fractional weights for exact ties. Teal, orange and purple row labels indicate membership in the BF list, PF list or both, respectively. Darker shading indicates higher frequency. (C) Pooled plasma and paired cohort-Q CSF/plasma AD effects, MSSM RNA log2 fold changes and published signed *Z*-statistics on the same protein rows. Protein effects use development SDs for pooled plasma and paired-participant SDs for Q. Red and blue denote negative and positive effects on separate scales; positive cognitive *Z* indicates better cognition, whereas positive pathology *Z* indicates greater burden. Asterisks denote corrected *q* < 0.05, including cell-type-wide MSSM DEG FDR. Charcoal outlines indicate inclusion in a pooled optimized panel for that cell-type under either approach. Gray denotes unavailable measurements; color-bar extensions indicate clipping. Published phenotype statistics are from Afshar et al. [5]. Supplementary Data 3.

### 2.9 Molecular and phenotypic characterization of recurrent proteins

For these 16 proteins, we examined their individual pooled-test plasma AD effects, RNA log2FCs across the six MSSM cell-types, paired CSF and plasma AD effects and published protein associations with AD-related phenotypes derived from Afshar et al. [5]. Pooled-test plasma coefficients were divided by the development-population abundance SDs.

Among the 439 eligible participants (251 AD and 188 controls) with same-visit, paired CSF-plasma measurements, we estimated AD effects for all proteins separately in each biofluid, divided each coefficient by the corresponding protein abundance SD, and visualized only the 16 recurrent proteins. Significance was then assessed using HC3 standard errors, with correction across the full assay family within each biofluid and model (Supplementary Methods S9).

Published SomaScan associations with cerebral amyloidosis (with and without APOE adjustment), cognitive function, AT8 tangles and Braak stage were further examined [5]. Amyloidosis and cognition estimates were derived from four cohorts, whereas AT8 tangle and Braak stage estimates were derived only from ROSMAP. Associations were represented as signed *Z* statistics, and our assay-matching and multiple-testing procedures are described in Supplementary Methods S10.

### 2.10 Correspondence with neuropathology- and cognition-associated transcriptional patterns

To examine panel proteins’ correspondence with AD pathology signatures, we used published RNA effects associated with six phenotypes from Mathys et al.’s atlas of 427 ROSMAP donors [10] (Supplementary Methods S11). The published logFCs represent transcriptional associations with continuous phenotypes and were estimated using muscat/edgeR. We used these published coefficients, reversing the signs of cognition and cognitive-change coefficients so that positive effects would indicate higher expression with greater neuropathological burden or poorer cognition across all six phenotypes.

For each frozen panel, we recalculated *ρ* between these RNA coefficients and GNPC AD-versus-control plasma effects from the pooled and LOCO test populations, retaining the selected assays. We matched published gene symbols to the frozen assay mappings, excluding ambiguous duplicate symbols and retaining tested genes regardless of significance. As neuronal RNA effects were reported at the subtype level, we did not evaluate correspondence with broad excitatory or inhibitory neuronal signatures.

Within each phenotype, cell-type and approach, we summarized the correlations of the three nominated configurations by their median, accounting for fractional weights when tied. We then took the median across phenotype-specific medians. CIs used 1,999 shared bootstrap resamples of the 848 eligible pooled-test participants (228 AD and 620 controls). In each draw, we recalculated plasma AD effects, correlations and medians, holding RNA effects, memberships and eligible comparisons fixed; the resulting intervals therefore reflect uncertainty arising from plasma participant sampling.

We also examined whether the correlations exceeded those obtained from proteins with similar AD associations in plasma. For each panel and phenotype, we drew 9,999 random sets from proteins with available RNA and held-out plasma effects, matched for absolute standardized development plasma AD effects (Supplementary Methods S11). The CI addresses uncertainty in the observed correlation, whereas the background test addresses whether the correlation exceeds those of similarly AD-associated random protein sets.

To assess the contribution of optimization and the overall selection process in capturing correspondence with phenotype RNA effects, we compared each optimized panel with its starting subset and a conventional plasma top-*k* subset ranked by plasma AD effects. The optimized and comparator sets were allowed to have different numbers of covered genes. For each comparison, we subtracted the comparator *ρ* from the optimized-panel *ρ*, using the available genes in each set. Within each cell-type and approach, differences were summarized first across configurations within each phenotype and then across phenotypes using the medians described above. Both correlations and the complete difference statistic were recalculated in each shared bootstrap draw (Supplementary Methods S12).

### 2.11 Cross-disease RNA-plasma and RNA-RNA correspondence

We next examined whether the nominated proteins also retained brain transcriptional patterns associated with other neurodegenerative diseases. We obtained cingulate cortex (CING) and middle temporal gyrus (MTG) single-nucleus PD RNA data from Menon et al. [16] (80 PD donors, 21 controls) and separately analyzed the two regions. Cell annotations were mapped to the six cell-types examined in MSSM, combining five cortical inhibitory neuronal populations before donor-level aggregation. We estimated PD-versus-control log2FCs using the pseudobulk differential expression workflow described for MSSM, adjusting for age group and sex (Supplementary Methods S13). The numbers of donors contributing to each region-cell-type analysis ranged from 77 to 80 for PD and from 15 to 18 for controls (Supplementary Methods S13). For exploratory comparisons with ALS and FTLD, we used published RNA logFCs from Pineda et al.’s BA9 dorsolateral prefrontal cortex analyses, estimated using limma with surrogate-variable adjustment [17] (Supplementary Methods S13). For each frozen panel, we correlated the original held-out GNPC AD-versus-control plasma effects with each RNA reference. Each correlation required at least eight finite gene-protein pairs and at least 70% coverage of the original panel. Correlations were summarized by configuration-weighted medians within each cell-type and approach.

As the correlations with different RNA references could be calculated across different genes, we restricted both correlations to the genes for which RNA effects in both diseases and plasma AD effects were available. The same coverage criteria were applied to these common genes. Within each panel, we calculated the difference between the ROSMAP AD RNA-plasma correlation and the non-AD RNA-plasma correlation (Δ*ρ*). The same GNPC participant-bootstrap draws were used to quantify uncertainty arising from plasma participant sampling.

Finally, we examined transcriptional correspondence within each cell-type between AD and PD using shared genes and summarized these correlations using the same configuration-weighted medians. Supplementary analyses included RNA–RNA correlations across all commonly tested genes and those mapped to GNPC proteins, alternative AD references, and comparisons with the starting and conventional top-*k* subsets. Optimized-versus-comparator AD-preference differences required equal covered counts after each set independently met the cross-disease eligibility criteria.

### 2.12 Multiple testing and reproducibility

Pointwise 95% CIs were not adjusted for multiplicity. For the phenotype-associated and cross-disease analyses, approximate two-sided centered bootstrap tests assessed whether correlations or paired differences differed from zero by comparing the absolute observed statistic with the magnitudes of bootstrap deviations from that statistic. Empirical upper-tail tests assessed whether correlations exceeded matched random protein backgrounds. BH correction used separate families for individual and aggregate tests, distinguishing endpoints and, where applicable, broad and subtype references and pooled and LOCO evaluations. The Figure 4 aggregate families comprised 48 phenotype-specific correlations, eight across-phenotype correlations and 16 comparator differences; the individual comparator family comprised 288 tests. Multiple-testing correction included all tests in each family, including disease references not displayed in the main figures. Benjamini–Yekutieli correction was also used in the phenotype-associated and cross-disease analyses to assess sensitivity to dependence among tests. Correction families and test counts are detailed in Supplementary Methods S11–S14. Stochastic GNPC analyses used reproducible random streams derived from seed 925; discovery and RNA-analysis seeds are documented (Supplementary Methods S15).

**Figure 4.**
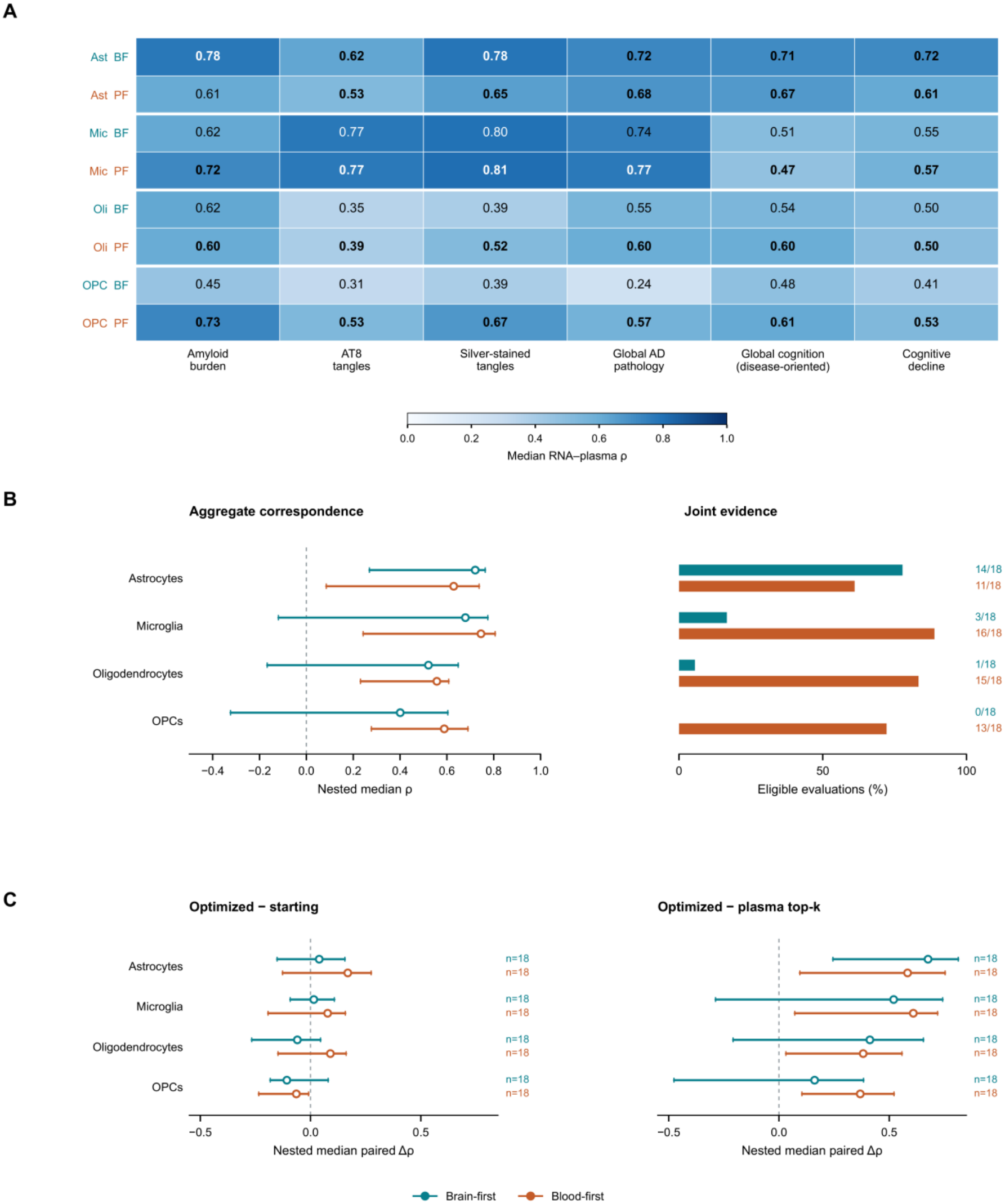
Correspondence with neuropathology- and cognition-associated brain transcriptional patterns. Correlations retain held-out GNPC plasma AD effects and use ROSMAP phenotype-associated RNA effects for four broad glial populations. Cognitive effects are oriented toward worse cognition or greater decline. (A) Configuration-weighted median *ρ* for each phenotype; darker blue indicates stronger correspondence. Bold values have pointwise 95% participant-bootstrap confidence intervals excluding zero. (B) Left: medians across configurations within each phenotype, then across phenotypes, with 95% bootstrap confidence intervals. Right: proportions of panel-phenotype evaluations jointly having a confidence interval entirely above zero and an AD-strength-matched background BH *q* < 0.05; labels give numerator/denominator. (C) Nested median optimized-minus-starting or optimized-minus-plasma-top-*k* differences, calculated within shared participant-bootstrap draws before aggregation. Positive values favor optimized panels; *n* denotes eligible evaluations. Each set requires at least eight finite pairs and 85% coverage of the frozen panel membership, with nonconstant effects; unequal covered counts are allowed. Error bars denote pointwise 95% confidence intervals; daggers denote aggregate BH *q* < 0.05. Intervals are conditional on fixed RNA effects and panel membership. Teal and orange denote brain-first and blood-first, respectively. Supplementary Data 4.

## 3 Results

### 3.1 Weak overall correspondence between brain RNA and plasma protein AD effects

We first examined whether AD-associated transcriptional changes in the brain corresponded to changes in the abundance of their encoded proteins in the plasma. In each of the six cell-types, 3,691-4,930 proteins had available MSSM RNA effects, with held-out RNA-plasma correlations ranging from −0.030 to 0.014 (Figure 1d). Restricting the analysis to proteins encoded by MSSM DEGs, or further requiring the genes to have concordant RADC effects, did not result in strong correspondence either. For example, the microglial *ρ* increased from 0.014 to 0.034 and 0.031 in the two restricted populations, and the inhibitory-neuron estimates were −0.012, −0.016 and −0.002.

None of the 18 held-out correlations significantly exceeded randomized gene-protein mapping benchmarks (*p* ≥ 0.1909). RNA-plasma directional agreement ranged from 40.6% to 52.0% and likewise did not exceed the benchmarks (*p* ≥ 0.1385). Correlations in the development population were also weak (*ρ* = −0.052 to 0.096; *q* ≥ 0.2574; Supplementary Data 1). We were therefore interested in identifying subsets of proteins whose plasma measurements could more strongly capture the brain transcriptional patterns.

### 3.2 Subset selection can identify panels retaining brain-plasma correspondence in held-out participants

Using the brain-first and blood-first approaches, we nominated three panels of distinct subset sizes for each of the six cell-types (Methods; Figure 1b). Of the 36 panels, 35 contained 10, 20 or 30 proteins (one brain-first oligodendrocyte panel contained 40), and 23 were selected from parents containing more than 70 proteins (Supplementary Data 2 and 6).

All 36 panels exhibited positive RNA-plasma correlations in the test population ( *ρ* = 0.515-0.964; Figure 2A), with blood-first panel correlations of 0.776-0.964 and brain-first panel correlations of 0.515-0.964. The pointwise 95% CIs excluded zero for 25 panels (17 blood-first and 8 brain-first), with inhibitory neurons being the only cell-type for which all six panels (across both approaches) achieved entirely positive CIs. On the other hand, despite point estimates of 0.745-0.863, none of the three brain-first microglial panels had a CI excluding zero.

The signed panel AD effect (*D*) was positive for all 36 panels (0.077-0.506) and significant after BH correction for 27 (18 blood-first and 9 brain-first). Blood-first panels also had a higher median *D* than brain-first panels (0.358 versus 0.209). Of particular interest, the inhibitory brain-first *H* = 80, *k* = 10 panel achieved a held-out *ρ* of 0.964 and a *D* of 0.490 (95% CI 0.293-0.704; *q* = 1.01 × 10^−4^). Conversely, none of the brain-first excitatory-neuron or OPC panels had significant *D* despite their positive correlations (Supplementary Data 2).

All 36 nominated panels had higher test correlations than their size-matched and AD-effect-matched random backgrounds after BH correction (*q* ≤ 0.0103 and *q* ≤ 0.0112, respectively), and exceeded a plasma top-*k* comparator’s correlation by 0.357-1.152 (Figure 2B). When we optimized blood-first parents at the same *H* and *k* as the nominated brain-first panels, the brain-first correlation was higher in nine comparisons, lower in seven and identical in two (median difference 0.002; range −0.158 to 0.136). Thus, restricting parent construction to proteins encoded by brain DEGs did not consistently improve correspondence over blood-first parent construction at matched sizes (Supplementary Data 2).

We next examined whether correspondence was retained when replacing MSSM RNA effects with those from ROSMAP. Coverage ranged from 96.7% to 100% for brain-first and from 80.0% to 96.7% for blood-first panels. Correlations with ROSMAP remained positive for 17 of 18 brain-first and 16 of 18 blood-first panels (median *ρ* = 0.626 and 0.528, respectively), with 19 CIs in total excluding zero (Supplementary Data 2). The three inhibitory brain-first panels retained correlations of 0.903, 0.823 and 0.796, all with positive CIs. In contrast, the blood-first astrocyte *k* = 10 panel’s *ρ* decreased from 0.952 with MSSM to −0.048 with ROSMAP on eight shared genes. Across configurations, MSSM- and ROSMAP-based correlations were positively associated in brain-first selection (*r*_s_ = 0.654) but weakly negatively associated in blood-first selection (*r*_s_ = −0.176; Figure 2C; Supplementary Data 2).

Although 30 of the 36 panels correlated more strongly with their nominated cell-type RNA effects than with those of any alternative cell-type (with one additional tie), none had a specificity-margin CI excluding zero on shared genes (Supplementary Data 6).

### 3.3 Cross-cohort reproducibility of RNA-plasma correspondence

In the LOCO analysis, all 36 correlation estimates were positive in cohorts A, G, Q and R, with median *ρ* of 0.721, 0.620, 0.623 and 0.372, respectively (Figure 3A). Of these, 36, 32 and 31 CIs excluded zero in A, G and Q, compared with 0 in R. In cohorts I and J, 28 and 34 correlations were positive. In contrast, 32 of the 36 estimates in cohort C were negative (median *ρ* = −0.339), although all CIs included zero (Supplementary Data 3).

The inhibitory brain-first *k* = 10 configuration retained positive correspondence across all seven rotations (*ρ* = 0.200-0.879; median 0.721), with five CIs excluding zero. The corresponding signed panel AD effects were also positive in all seven cohorts (*D* = 0.136-0.917), six of which were significant after BH correction. At *k* = 20 and 30, median correlations were lower (0.526 and 0.447, respectively), and both configurations yielded negative estimates in cohort C (Supplementary Data 3).

### 3.4 Recurrent protein nomination and molecular characterization

We then specifically examined repeatedly nominated proteins in the LOCO analysis for their plasma AD associations. Of the 234 proteins represented in the pooled primary panels, the ten most frequently nominated after optimization under each approach comprised 16 distinct proteins (Figure 3B). Six of these (BPTF, CREBBP, RTN1, CIRBP, RBM3 and NT5C) were repeatedly nominated under brain-first selection despite never appearing in plasma top-*k* sets. RTN1 was present in 23.0% of brain-first starting subsets and 34.9% of optimized subsets, whereas CREBBP decreased from 69.8% to 32.5%. Under blood-first selection, PDE5A nomination frequency increased from 7.1% of top-*k* sets to 31.7% of starting subsets and 50.4% of optimized subsets, whereas CNDP1 nomination frequency decreased from 100% to 83.3% and 44.7%, respectively (Supplementary Data 3). Frequencies for the broader protein population, parent inclusion and conditional retention are recorded in Supplementary Data 6.

Of the 16 recurrent proteins, 9 had positive pooled plasma AD effects (Figure 3C), and 7 had negative effects. Plasma effects in cohort Q agreed in direction with the pooled estimates for all 16, whereas the CSF and plasma AD effects in cohort Q agreed for only eight. SPC25 and LRRN1 had positive AD effects in both biofluids, with significant CSF associations (*q* = 0.023 and 0.026). Their published associations with amyloidosis were positive (*Z* = 15.693 and 11.526) and those with cognition were negative (*Z* = −6.675 and −6.031). Conversely, NPTXR and OMG had negative pooled plasma AD effects and positive published associations with cognition (*Z* = 5.084 and 4.137; both *q* < 0.01). CIRBP, RBM3 and NT5C had negative RNA effects across all six cell-types but limited evidence of individual protein-phenotype associations after correction (Supplementary Data 3).

### 3.5 Selected panels retain transcriptional patterns associated with neuropathology and cognition

To examine the relevance of the nominated panels to AD neuropathology and cognition, we recalculated correlations using six phenotype-associated RNA references from ROSMAP while retaining the original GNPC plasma AD effects. The 48 median correlations across the four glial cell-types, six phenotypes and two selection approaches were all positive (*ρ* = 0.240-0.808), with 29 pointwise CIs excluding zero (Figure 4A). Brain-first astrocyte panels retained correlations of 0.624-0.782 across all six phenotypes, all with positive CIs. Microglial panels showed particularly high correlations with tangle-associated RNA effects: under blood-first selection, *ρ* reached 0.770 for AT8 tangles and 0.808 for silver-stained tangles, compared with 0.469 for global cognition and 0.568 for cognitive decline. A similar pattern was observed under brain-first selection (0.774 and 0.795 for tangles versus 0.505 and 0.553 for cognition and decline), although all six brain-first microglial CIs included zero. Given the strong neuropathology-associated correspondence of the microglial panels, we examined changes in *ρ* upon individually omitting their constituent proteins. Omitting C5 and LTA4H reduced correspondence in all 36 and 12 respective panel-phenotype evaluations containing these proteins, whereas omitting other proteins, such as DOCK2, consistently increased correspondence (Supplementary Data 6).

We then summarized correspondence across the six phenotypes (Figure 4B). All eight cell-type and approach combinations had positive overall median correlations, including brain-first astrocytes (*ρ* = 0.721, 95% CI 0.269–0.764) and blood-first microglia (*ρ* = 0.745, 95% CI 0.242–0.806). Of the 72 individual panel-phenotype evaluations under each approach, 18 brain-first and 55 blood-first evaluations had both a positive pointwise CI and a significant AD-strength-matched background test. This difference was most apparent in microglia (3/18 brain-first versus 16/18 blood-first), oligodendrocytes (1/18 versus 15/18) and OPCs (0/18 versus 13/18). Astrocytes were the exception, with more brain-first than blood-first evaluations meeting both criteria (14/18 versus 11/18; Supplementary Data 4, 7).

To examine whether phenotype-associated correspondence was already captured during starting-subset selection or improved through subsequent optimization, we compared the optimized panels with their starting subsets and plasma-only top-*k* sets (Figure 4C). The optimized-minus-starting aggregate differences were small (Δ*ρ* = −0.107 to 0.169), and none had a positive pointwise CI or was significant after BH correction. In contrast, all eight aggregate differences relative to plasma-only top-*k* sets were positive (0.161-0.676), five of which had CIs excluding zero. The largest difference was observed for brain-first astrocytes (0.676, 95% CI 0.245-0.813); blood-first microglia also showed a positive difference (0.609, 95% CI 0.071-0.719). However, none of these differences remained significant after BH correction (minimum *q* = 0.062; Supplementary Data 4).

### 3.6 Preferential AD correspondence varies across cell-types and PD RNA references

Finally, we examined whether the nominated panels preferentially retained AD-associated transcriptional patterns or also retained those associated with PD (Figure 5A). The GNPC AD-versus-control plasma effects remained unchanged throughout. When replacing MSSM with ROSMAP AD RNA effects, the median correlation decreased from 0.939 to 0.211 for blood-first excitatory-neuron panels. In contrast, brain-first astrocyte and inhibitory-neuron panels and blood-first oligodendrocyte panels retained ROSMAP correlations of 0.872, 0.823 and 0.789, respectively. Correspondence also extended to PD RNA effects and differed between brain regions: brain-first inhibitory-neuron panels had median correlations of 0.370 with PD CING and 0.746 with PD MTG. Brain-first microglial panels also had higher correspondence with MTG than CING (0.815 versus 0.331), whereas the reverse was observed under blood-first selection (0.304 versus 0.667).

**Figure 5.**
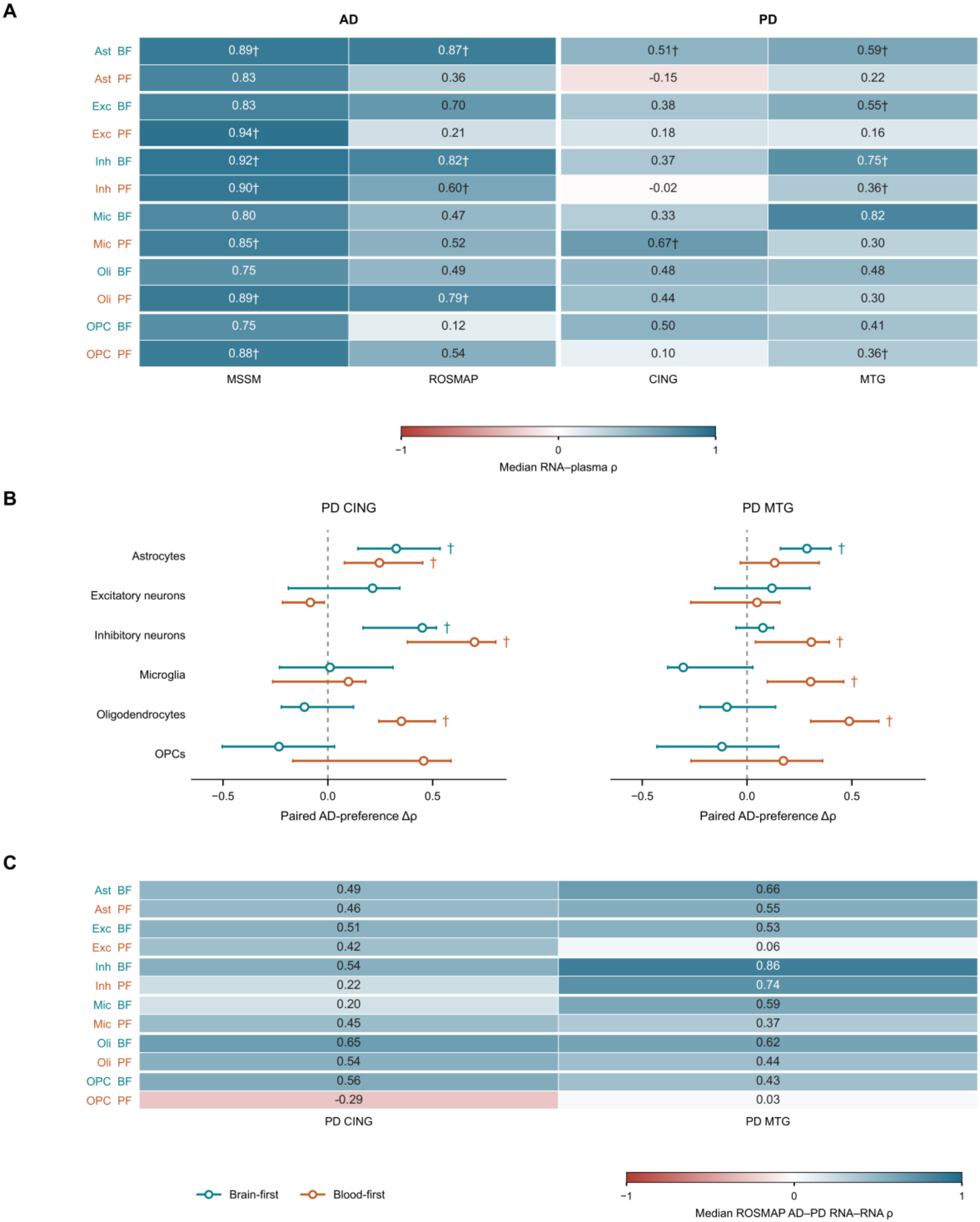
Brain-plasma correspondence across AD and PD transcriptional signatures. All plasma effects represent held-out GNPC AD-versus-control differences. (A) Slot-weighted median RNA–plasma *ρ* using MSSM AD, ROSMAP AD and Menon PD cingulate cortex (CING) or middle temporal gyrus (MTG) references. (B) Paired ROSMAP AD-minus-PD correlation differences calculated on identical covered genes within each panel before aggregation. Positive values favor AD; negative values favor PD. Error bars denote pointwise 95% participant-bootstrap confidence intervals, conditional on fixed RNA effects and panels. Daggers in A and B denote aggregate BH *q* < 0.05 across the full testing families. (C) Slot-weighted median ROSMAP AD–PD RNA–RNA *ρ* on the same gene intersections as B, without plasma-bootstrap inference. Blue and red denote positive and negative heatmap correlations, respectively. All aggregates contain three eligible configurations, each requiring at least eight finite pairs and 70% membership coverage with nonconstant effects. Teal and orange denote brain-first and blood-first, respectively. Supplementary Data 5.

To assess preferential AD correspondence, we compared correlations with AD effects from ROSMAP and PD RNA effects from Menon et al. on shared genes within each panel (Figure 5B). Of the 24 aggregate comparisons, 9 favored AD after BH correction, with none significantly favoring PD. Brain-first astrocytes showed preferential correspondence with AD over both PD CING (Δ*ρ* = 0.326, 95% CI 0.144-0.535; *q* = 0.013) and MTG (0.286, 95% CI 0.159 - 0.400; *q* = 0.009). Blood-first inhibitory neurons and oligodendrocytes also showed significant AD preference against both regions (inhibitory: Δ*ρ* = 0.700 and 0.306; oligodendrocytes: 0.351 and 0.488, respectively). Blood-first astrocytes showed significant AD preference against CING alone. For brain-first inhibitory neurons, preferential AD correspondence was evident against CING (Δ*ρ* = 0.451, 95% CI 0.168–0.518; *q* = 0.015), but not MTG (0.075, 95% CI −0.053 to 0.126; *q* = 0.256). Conversely, blood-first microglia preferentially corresponded to AD over MTG (0.303, 95% CI 0.097–0.460; *q* = 0.035), but not over CING (0.099, 95% CI −0.263 to 0.181; *q* = 0.517). The brain-first microglial margin against MTG was negative but was not significant after correction (−0.304, 95% CI −0.379 to 0.027; *q* = 0.074; Supplementary Data 5).

We further examined whether these patterns were accompanied by similarities between the underlying AD and PD RNA effects on the same genes (Figure 5C). Among inhibitory-neuron panels, the median RNA-RNA correlation was higher for AD versus PD MTG than for AD versus PD CING under both approaches (brain-first: 0.863 versus 0.539; blood-first: 0.738 versus 0.220). For both approaches, this greater transcriptional similarity coincided with higher PD RNA-plasma correspondence and smaller AD-preference margins.

Of note, blood-first microglial panels had the highest phenotype-associated joint evidence rate (16/18; Figure 4B), yet did not exhibit significant AD preference over PD CING. By comparison, blood-first oligodendrocyte and brain-first astrocyte panels combined consistent phenotype-associated evidence with significant AD preference against both PD regions. Brain-first inhibitory neurons, despite their reproducible AD correspondence across plasma cohorts, also retained PD MTG transcriptional patterns. Thus, preferential AD correspondence was not a necessary feature of panels that retained neuropathology- and cognition-associated transcriptional patterns. Exploratory ALS and FTLD analyses, for which fewer panels met coverage requirements, as well as additional cross-disease and RNA–RNA comparisons, are provided in Supplementary Data 7.

## 4 Discussion

We found little overall correspondence between AD-associated brain RNA and plasma protein changes, even when restricting the analysis to brain DEGs, but recovered strong correspondence within selected protein subsets. These subsets included previously identified circulating biomarker candidates and proteins that would have been overlooked by conventional plasma top-*k* selection, and their correspondence extended to transcriptional patterns associated with neuropathology and cognition, with varying consistency across cell-types and approaches. Comparisons with PD further distinguished neuropathological relevance from preferential AD correspondence. Together, our findings provide a complementary strategy for plasma biomarker nomination by incorporating brain transcriptional information into selection traditionally guided by differential abundance and clinical prediction [2, 4, 6, 7].

Previous plasma biomarker studies have incorporated information from other tissues and clinical measurements at different discovery stages. Imam et al. identified disease-associated plasma signatures and constructed a clinical severity protein score, while Heo et al. developed a seven-protein AD prediction model and evaluated its associations with CSF and imaging biomarkers [2, 4]. Afshar et al. selected proteins associated with cerebral amyloidosis to construct predictive ratios [5]. Other studies have used central nervous system molecular information to guide peripheral biomarker discovery more directly. Oh et al. developed a plasma signature of cognitive impairment using candidates enriched for synaptic proteins associated with impairment in CSF [13], while Lutz et al. used brain microglial transcriptional information to develop a blood monocyte RNA signature for AD classification [14]. Dan and Chiam identified candidates through overlapping brain and plasma protein changes and characterized their cellular expression using brain single-cell RNA data [12]. Our approach extends these strategies by selecting circulating proteins to preserve the relative ordering of AD-associated transcriptional effects in each brain cell-type. Restricting the analysis to proteins encoded by brain DEGs failed to recover strong correspondence (Figure 1), whereas selecting smaller subsets recovered correspondence in held-out plasma participants (Figure 2). The collective ordering of molecular effects thus offers an additional nomination criterion beyond individual plasma association strength.

Comparisons between selection approaches provide insight into parent construction, starting-subset selection and optimization. At matched parent and subset sizes, differences in correspondence between brain-first and blood-first panels were small and bidirectional. While primary blood-first panels generally exhibited stronger collective plasma AD effects, brain-first panels were more consistent between the MSSM and ROSMAP RNA references (*r_s_* = 0.654 versus *r_s_* = −0.176). Of the 36 nominated panels, 23 were selected from parents containing more than 70 proteins (Supplementary Data 2 and 6), suggesting that a larger candidate population may facilitate identification of subsets with strong training correspondence. For phenotype-associated RNA effects, all eight aggregate comparisons (four eligible cell-types, two approaches) with conventional plasma top-*k* sets favored optimized panels in point estimates, although neither these comparisons nor those against starting subsets reached significance after multiple-testing correction. The substantial phenotype-associated correspondence already captured by RNA-informed starting subsets suggests that even simple incorporation of brain transcriptional information into plasma protein ranking may help prioritize biomarkers relevant to AD neuropathology.

Recurrent protein nomination illustrates the complementary value of these strategies. C5, LRRN1, SPC25 and PDE5A were among the ten most frequently nominated proteins under both approaches. SPC25 was included in Heo et al.’s seven-protein AD model and Afshar et al.’s eight-protein amyloidosis ratio, while LRRN1 was an important feature in a model of MCI-to-AD progression [4, 5, 23]. Both exhibited AD-associated RNA changes in multiple brain cell-types and increased protein abundance in plasma and CSF. Their associations with APOE genotype may be particularly relevant to their strong published amyloidosis associations [2, 5]. Brain-first selection also repeatedly nominated RTN1, CIRBP, RBM3 and NT5C, none of which appeared in conventional plasma top-*k* sets. RTN1 showed broadly positive brain RNA effects, whereas the other three genes had negative effects in all six cell-types. Yu et al. prioritized platelet RTN1 for cognitive impairment classification [24], though their RNA effects were opposite in direction to ours. RBM3 contributes to synaptic protection in experimental neurodegeneration models, and its abundance was reduced in human AD brain relative to controls and pathological aging [25, 26]. NT5C was previously reported to decrease in AD plasma across five GNPC cohorts [2]; coupled with its widespread downregulation in the brain, this warrants investigation into whether the two observations reflect a single response that diffused across the blood-brain barrier. Conversely, APOD, CNDP1 and BCL2A1 were frequently nominated under conventional and blood-first selection but absent from optimized brain-first panels. APOD was previously nominated through integration of brain and plasma proteomics, while CNDP1 was a prominent constituent of a plasma-based brain aging model associated with cognitive decline [12, 27]. These proteins exhibited more heterogeneous or less pronounced transcriptional alterations across brain cell-types than those preferentially nominated by brain-first selection. The two approaches thus offer complementary ways of recovering established circulating biomarkers and prioritizing candidates with prominent AD-associated brain transcriptional alterations.

Among the eligible cell-types, microglial panels exhibited particularly strong correspondence with RNA effects associated with amyloid burden, neurofibrillary tangles and global AD pathology. C5 was present in all six optimized microglial panels and showed positive AD-associated effects in plasma and MSSM microglial RNA. Its omission reduced correspondence in all 36 panel–phenotype evaluations (Supplementary Data 6). Schartz et al. demonstrated the relevance of complement signaling to AD by showing that C5aR1 antagonism suppressed inflammatory glial responses in an AD mouse model [28]. Similarly, LTA4H exhibited positive plasma AD effects and positive RNA associations with all four neuropathological phenotypes; its omission reduced correspondence in all 12 applicable evaluations. Rangaraju et al. identified LTA4H and COTL1 within the same neuropathology-associated glial protein module and demonstrated increased COTL1 abundance in human AD brain, its association with Braak stage, and its localization to microglia [29]. COTL1 supports 5-lipoxygenase activity, while LTA4H catalyzes leukotriene B4 synthesis. Recovery of C5, LTA4H and COTL1 within microglial panels illustrates how cell-type-resolved protein nomination may help prioritize circulating proteins relevant to the pathological processes associated with individual brain cell populations.

Strong neuropathology-associated correspondence was not restricted to panels that preferentially corresponded to AD. Blood-first microglial panels met both phenotype-associated evidence criteria in 16 of 18 evaluations and retained substantial correspondence with PD CING RNA effects. In contrast, brain-first astrocyte and blood-first oligodendrocyte panels combined consistent phenotype-associated correspondence with significant preference for the AD reference over both PD regions. Brain-first inhibitory-neuron panels were particularly reproducible across AD plasma cohorts and RNA references, yet also corresponded strongly to PD MTG RNA effects. Shwab et al. identified shared inhibitory neuronal responses across neurodegenerative diseases while finding broader transcriptomic divergence between AD and PD [30]. Among our nominated inhibitory-neuron genes, greater RNA-RNA similarity between PD and AD for MTG than CING could explain the stronger PD RNA-plasma correspondence in MTG under both approaches. Cross-region heterogeneity has been demonstrated before: Menon et al. reported that PD-associated neuronal population changes were more pronounced in CING than MTG, while multiregion AD profiling has found regional variation in cellular vulnerability and transcriptional disease signatures [16, 31]. Therefore, these studies could contextualize regional differences observed using the same plasma AD effects. Evaluating selected proteins against multiple disease and regional RNA references could therefore help identify proteins capturing shared transcriptional patterns across neurodegeneration and those capturing more AD-specific patterns.

In summary, brain-informed nomination could complement conventional proteomic biomarker selection based on clinical diagnosis, pathology, progression or predictive performance. We show that protein subsets can preserve disease-associated molecular changes in the brain, and incorporating this into subset selection across cell-types, phenotypes and diseases may help prioritize panels for different biological questions, from shared neurodegenerative responses to molecular alterations specific to a cell-type or pathological phenotype.

Several limitations affect the interpretation and generalizability of our findings. Unlike other GNPC cohorts, cohort C exhibited predominantly negative correspondence. Although we could not identify this cohort, a PD proteomics preprint also reported widespread reversals of its plasma protein effects [32], motivating further investigation of population and technical differences. Dataset independence also warrants consideration. Choi et al. reported that the source PsychAD RADC and Mathys datasets share six donors [33]. RADC provided only directional support for brain-first eligibility rather than RNA effects for optimization and should not be considered independent of ROSMAP. Independence between GNPC and the published protein–phenotype data could not be established.

Our analysis examined group-level molecular effects across gene–protein pairs rather than individual-level correspondence between paired brain transcriptomic and plasma proteomic measurements. Access to published ROSMAP differential expression estimates, rather than the underlying snRNA-seq data, also precluded harmonization of differential expression pipelines across RNA references. Consequently, participant-bootstrap intervals captured uncertainty only in plasma effect estimates, while brain RNA effects and panel memberships remained fixed. Furthermore, LOCO analyses inherited subset sizes from pooled selection and involved overlapping training populations across rotations, limiting their interpretation as independent panel derivations. Finally, assay reproducibility does not establish target specificity, and matching by protein target may involve different assays [34].

Future investigations integrating brain transcriptomic and circulating proteomic measurements with clinical and neuropathological outcomes could extend these findings toward individual-level characterization of cross-compartment correspondence, development of peripheral biomarkers predictive of brain pathology, and clarification of the extent to which circulating molecular alterations reflect brain-associated or systemic responses to AD.

## 5 Conclusion

Although AD-associated transcriptional changes in the brain showed little correspondence with plasma protein changes across the measured proteome, we demonstrated that selected subsets of plasma proteins could retain these transcriptional patterns in held-out populations. Incorporating brain transcriptional information recovered previously identified circulating biomarkers while prioritizing proteins overlooked by conventional plasma selection. The nominated panels also retained transcriptional patterns associated with neuropathology and cognition, while cross-disease comparisons distinguished neuropathological relevance from preferential AD correspondence. Together, our findings establish brain transcriptomics as a complementary basis for circulating biomarker nomination in AD and motivate further investigation of the molecular relationships between central and peripheral responses to disease.

## ACKNOWLEDGMENTS

OpenAI ChatGPT and Codex assisted in refining the language of the manuscript and developing the analysis scripts of this study. The authors reviewed the resulting content and remain responsible for the final manuscript.

## AUTHOR CONTRIBUTIONS

C.Z. designed the study, conducted all analyses and drafted the manuscript; M.S. and D.K. assisted in the design and development of manuscript figures; M.S., L.S., Y.N. and D.K. assisted in reviewing the manuscript; Y.N. obtained the GNPC dataset and designed its analysis enclave; D.K. obtained the necessary funding to support this study.

## DATA AVAILABILITY

This study did not generate new experimental data; additional data and study details beyond the supplementary data and methods are available from the corresponding author upon reasonable request.

