## Supplementary Methods + Figures for "Selective correspondence between brain transcriptional patterns and plasma proteomics in Alzheimer’s disease"


### S1. Participant eligibility and data provenance

PsychAD MSSM and RADC dorsolateral prefrontal cortex data were obtained from the public collection described by Fullard et al. [1]. AD donors had positive AD status, the disease label “dementia || Alzheimer disease” and negative Parkinson’s disease status; controls had negative AD status, the disease label “normal” and negative Parkinson’s disease status. We retained the deposited cell-type annotations and nuclei with more than 500 unique molecular identifiers (UMIs) and less than 5% mitochondrial counts. We did not perform additional doublet detection with scDblFinder or require genes to be detected in at least 50 cells. Donors were at least 60 years old and had recorded sex. After filtering, counts were summed within each donor and cell-type to construct pseudobulk profiles, requiring at least 50 eligible nuclei and a nonempty library per profile. Eligibility was assessed separately for each cell-type (Table S1).

Age group, sex and ancestry were considered as covariates in differential expression analysis. Constant covariates and covariate blocks that resulted in rank deficiency or fewer than ten residual degrees of freedom were excluded. RNA integrity number (RIN), postmortem interval and biological library/pool batch were unavailable. We filtered low-expression genes using edgeR’s `filterByExpr` (minimum count 10, minimum total count 15). Following TMM normalization [2], we used robust dispersion estimation and robust quasi-likelihood fitting in edgeR [3]. Benjamini–Hochberg (BH) correction was applied across tested genes separately for each cohort and cell-type.

Table S1: Eligible donors by brain cell-type. Counts are donor–cell-type profiles, with donors shared across rows. The unique totals eligible in at least one cell-type were 318 AD and 191 controls in MSSM, and 41 AD and 21 controls in RADC.

| Cell-type | MSSM AD | MSSM control | RADC AD | RADC control |
| --- | ---: | ---: | ---: | ---: |
| Astrocyte | 312 | 190 | 40 | 20 |
| Excitatory | 296 | 183 | 39 | 21 |
| Inhibitory | 294 | 183 | 38 | 20 |
| Microglia | 279 | 167 | 37 | 18 |
| Oligodendrocyte | 314 | 190 | 41 | 21 |
| OPC | 290 | 186 | 37 | 21 |

GNPC plasma and clinical data were obtained through AD Workbench [4]. Eligible samples had `sample_type=Sample`, `row_check=PASS`, EDTA plasma, valid participant and cohort identifiers, a recorded valid visit, age 18–110 years, recorded sex and a plate identifier. We retained each participant’s earliest eligible visit, excluding ambiguous duplicate records at that visit. Non-Q records linked to Q participants and participants linked to multiple non-Q contributors were excluded. AD/control counts were 244/404 in A, 261/825 in C, 132/1,173 in G, 80/141 in I, 84/213 in J, 255/192 in Q and 101/160 in R. We used the combined MCI/SCI label from the GNPC clinical metadata. Unknown

Parkinson's disease, frontotemporal dementia or amyotrophic lateral sclerosis status was permitted, whereas participants with unknown AD or MCI/SCI status could not be classified as AD or control.

Participants were assigned to development and test partitions stratified by cohort and diagnosis, with all records from the same participant assigned to the same partition. The development population comprised 3,412 participants (926 AD and 2,486 controls), and the test population comprised 853 participants (231 AD and 622 controls). After the model-support exclusions described in S3, 848 test participants (228 AD and 620 controls) remained. We used the anonymized GNPC V1 clinical, sample metadata, participant-mapping and proteomic tables; the minor release could not be independently verified.

MSSM RNA effects were used for protein selection and optimization, whereas RADC effects provided directional support for brain-first eligibility. Mathys ROSMAP AD and continuous-phenotype estimates were used only after selection (S7 and S11). We estimated PD RNA effects from Menon et al.'s public single-nucleus data and obtained ALS/FTLD effects from Pineda et al.'s published tables (S13). Choi et al. reported six shared donors between the PsychAD RADC resource ($n = 152$) and the Mathys dataset they examined ($n = 406$) [5]. The overlap is at the resource level; its extent within individual RNA contrasts could not be established. RADC and ROSMAP are therefore not independent references.

### S2. Assay selection and measurement quality

We restricted candidate assays to the available gene universe. We excluded assays targeting nonhuman proteins, those without a UniProt accession and those with multiple accessions. Positive measurements on the linear relative fluorescence unit (RFU) scale were log2-transformed, and measurements already on the log2 scale were retained. Sentinel and nonfinite values were treated as missing. Within each training population, eligible assays had complete finite measurements and an abundance SD $> 10^{-10}$. Missing measurements were not imputed. Both approaches used the same assay selection within a given training partition.

We compared the technical variability of assays targeting the same gene using cohort–plate combinations with exactly three eligible quality control (QC) wells on plates represented in training. Groups of six wells were not subdivided. Assays required three finite QC measurements per plate and at least ten qualifying plates in each of at least three cohorts. Plate coefficients of variation (CVs) were calculated as $100\,\mathrm{SD}/\mathrm{mean}$ on the linear scale. For log2 QC measurements, subtracting the maximum before exponentiation yielded proportional linear measurements without altering the CV. To give cohorts equal weight, we calculated the median plate CV within each cohort, followed by the median across cohorts (cohort-balanced CV).

Pairwise comparisons between supported assays targeting the same gene were restricted to common qualifying plates, requiring at least ten plates in each of at least three cohorts. In each of 1,999 paired bootstrap resamples, we sampled the common plates with replacement within each cohort, maintaining the plate count and using the same sampled plates for both assays. We recalculated the difference in cohort-balanced CVs in every draw. Assay A was preferred to assay B if the observed difference (A minus B) was at most $-0.5$ percentage points, the upper bound of the paired 95% bootstrap interval was below zero, and A had the lower overall cohort-balanced CV. Assays with a preferable alternative were excluded. If multiple assays remained, one was selected using a stable assay ordering and a gene-specific seed derived from 925. Genes without supported assays were excluded. QC comparisons used plates represented in training but only technical QC measurements, not participant measurements or clinical outcomes.

This procedure assumed that the three QC wells contained equivalent material and that the recorded RFU scale was correct. The available data provenance did not independently verify these assumptions or all GNPC-specific transformations. Lower CV does not establish target specificity; the 0.5-percentage-point threshold was an operational choice. In a sensitivity analysis, we additionally required at least 95% of relevant measurements to exceed the buffer mean plus three SDs on supported training plates. This criterion served as a proxy for above-background measurements rather than a validated detection limit.

### S3. Plasma models and score construction

Within each training or evaluation population, we regressed log2 protein abundance on AD status, continuous age, sex, cohort and cohort-specific plate. Redundant nuisance columns were identified by QR decomposition. Models required at least 30 participants (at least ten cases and ten controls), at least ten residual degrees of freedom and a residual AD sum of squares $> 10^{-8}$. Singleton cohort–plate groups and observations with nuisance leverage $\geq 1 - 10^{-8}$ were iteratively excluded; robust inference additionally required full-model leverage below this threshold.

Let $a_g$ denote the MSSM RNA log2 fold change for gene $g$ in the corresponding cell-type, $\beta_g$ the adjusted AD-minus-control difference in log2 abundance of its mapped protein, and $s_g$ the abundance SD across all participants in the relevant training partition. We used $\beta_g/s_g$ to rank proteins in training. RNA–plasma correspondence was quantified by Spearman's correlation across gene–protein pairs,

$$\rho = \text{corr}_{\text{Spearman}}(a_g, \beta_g),$$

using average ranks for ties and unstandardized plasma effects. Assay identities and score parameters were determined in training, whereas plasma AD coefficients were estimated separately in each evaluation population.

For a panel $P$ of size $k$, let $x_{ig}$ denote participant $i$'s log2 abundance of protein $g$, and $\mu_g$ and $s_g$ its mean and SD across training participants. We calculated the signed score as

$$\bar{S}_i(P) = \frac{1}{k} \sum_{g \in P} \text{sign}(a_g) \frac{x_{ig} - \mu_g}{s_g}, \qquad S_i(P) = \frac{\bar{S}_i(P)}{\text{SD}_{\text{training controls}}\{\bar{S}(P)\}}.$$

An RNA effect of zero received a sign weight of zero; RNA effect magnitudes and p-values did not determine score weights. The denominator was required to be finite and greater than $10^{-10}$. Training-derived means, SDs, RNA signs and the score denominator were held fixed when calculating validation and test scores. The panel AD effect $D(P)$ was the AD coefficient from regression of $S_i(P)$ with the same covariates as the protein abundance model, expressed in training-control score SD units.

During optimization, the training $D$ was calculated as the mean of $\text{sign}(a_g)\beta_g/s_g$ across the selected proteins divided by the training-control SD of the raw score. The denominator was obtained from the covariance matrix of the signed standardized abundances among training controls. For evaluation of the final panel, we fitted the participant-level score regression directly.

### S4. Optimization and nomination rules

Brain-first parent ranking used $\text{sign}(a_g)\beta_g/s_g$ among eligible proteins encoded by protein-coding MSSM DEGs ($q < 0.05$) with finite, same-direction RADC effects, without requiring RADC significance. Blood-first parent ranking used $|\beta_g/s_g|$ among eligible proteins with finite MSSM RNA effects. Parents comprised the first $H$ proteins in the respective rankings, with no parent-significance requirement. We examined feasible sizes $H = 10, 20, \ldots, 100$ and $k = 10, 20, \ldots, H$. For both approaches, starting subsets comprised the $k$ proteins within each parent ranked highest by $\text{sign}(a_g)\beta_g/s_g$.

For $k < H$, optimization required finite starting $\rho$ and finite positive starting score effect $D_0$. At each iteration, we evaluated single-protein exchanges within the parent and selected the exchange yielding the highest $\rho$ subject to an increase of more than $10^{-4}$ and $D_{\text{new}} \geq 0.9D_0$ and $D_{\text{new}} \geq D_{\text{current}} - 0.1D_0$. Among candidate correlations within $10^{-12}$ of one another, we preferred the higher $D$ when candidate $D$ values differed by more than $10^{-12}$; otherwise, we retained stable enumeration order. Optimization ended when no eligible exchange remained. Searches reaching either limit of $5k$ accepted swaps or two million candidate evaluations were invalidated.

For $k = H$, we evaluated the entire parent without requiring positive initial $D_0$. Nomination required valid results in all five cross-validation folds and positive mean validation $D$. For each approach, cell-type and $k$, we averaged the five validation correlations for each $H$ and retained all parent sizes with the highest mean. We then ranked distinct subset sizes by their best mean validation $\rho$ to nominate three sizes. Nomination ties were defined by exact equality of unrounded statistics, without favoring smaller $H$ or $k$; a tie at the third-size cutoff could therefore yield more than three sizes. In the pooled analysis, the 36 primary slots comprised exactly 36 configurations. Additional matched-$k$ panels selected their own best $H$, distinct from the blood-first comparators optimized at the exact $H$ and $k$ of the primary panels.

For each fold, we recorded initial and final training $\rho$ and $D$, validation $\rho$ and $D$, accepted swaps, candidate evaluations and stopping status. Parent summaries included the range of foldwise correlations and the largest validation association p- and q-values. Comparisons with random parents in the development population were summaries only and did not determine eligibility for optimization. To obtain frozen panels, we repeated selection using the entire development population, rather than combining memberships across folds. Training trajectories and validation results are presented in Supplementary Figure S1 and Supplementary Data 6; frozen pooled nominations are provided in Supplementary Data 2.

### S5. Frozen-panel evaluation and participant-bootstrap uncertainty

We performed 1,999 participant-bootstrap resamples in the pooled test population and each of the seven held-out LOCO cohorts. Participants were sampled from the model-supported evaluation population (848 in the pooled test population), with replacement within cohort and diagnosis strata and with stratum sizes preserved. For LOCO, resampling was restricted to the held-out cohort and stratified by diagnosis. Each sampled participant retained their protein measurements and covariates; repeated selections contributed at their sampled multiplicities. Draws were shared across proteins, panels, approaches and RNA references within each evaluation population.

In each draw, we refitted the plasma regressions with the covariates and model-support criteria in S3, including removal of saturated observations where necessary. Draws with unsupported estimates were not replaced. We held the discovery population, assay identities, panel membership, $H$, $k$, score parameters and RNA effects fixed and recalculated RNA–plasma $\rho$, panel AD effect $D$, directional agreement and paired differences. Pointwise 95% confidence intervals (CIs) were calculated from the 2.5th and 97.5th percentiles (R quantile type 7), requiring at least 99% valid draws per statistic. These intervals quantify plasma sampling uncertainty conditional on the selected panels, RNA effects and cohort and diagnosis composition, without accounting for uncertainty in RNA donor sampling or panel discovery. Random streams were derived from seed 925.

We tested the panel AD coefficient using HC3 standard errors [6], with test statistic $D/\mathrm{SE}(D)$ and $t$ inference using residual degrees of freedom. BH correction was applied across 36 pooled and 252 LOCO primary slots separately, with matched-only panels corrected separately. HC3 model-based intervals and participant-bootstrap intervals for $D$ are distinct. Correlation p-values against zero were not derived from these intervals; centered-bootstrap testing for phenotype and cross-disease correspondence is described in S11–S14.

For slots containing tied $H$ configurations, we averaged correlation estimates across configurations, including within each bootstrap draw. For combined score associations, we averaged the frozen participant scores across configurations before regression, rather than averaging p-values. A failure in any required configuration invalidated the combined result. Individual configuration results are also provided.

Pointwise intervals were not adjusted for multiple testing (S14). Ranges across validation folds or LOCO cohorts and random-panel reference ranges are distinct from participant-bootstrap CIs.

### S6. Random-panel and mapping benchmarks

The broad comparison universe comprised eligible measured proteins with finite corresponding cell-type RNA effects and finite absolute standardized development plasma AD effects. For the DEG-only sensitivity analysis, we additionally required MSSM $q < 0.05$, without requiring RADC directional agreement. In each of 9,999 random draws, we sampled $k$ distinct proteins; proteins could recur across draws or overlap with the observed panel. For association-strength matching, we divided absolute standardized development plasma AD effects into up to 20 quantile bins, collapsing duplicate cut points, and matched the number of proteins in each bin to the nominated panel. Infeasible matches were not accommodated by widening bins. If any random-draw statistic was undefined, the empirical p-value was unavailable.

We summarized the random distributions by their median and 2.5th and 97.5th percentiles and calculated upper-tail empirical p-values and observed $\rho$ percentiles. Percentiles assigned half weight to ties within $10^{-12}$. The deterministic plasma top-$k$ and optimized same-$H/k$ comparators used their corresponding eligibility universes and frozen test effects. An optimized blood-first comparator could be identical to a blood-first nomination. These benchmarks did not repeat discovery after randomizing RNA–protein mappings.

Before protein selection, we evaluated three nested gene populations: all eligible measured genes, MSSM DEGs and MSSM DEGs with directional support in RADC. In each population, 9,999 permutations reassigned RNA effects to protein identities, holding plasma effects, membership and the marginal distribution of RNA effects fixed. We evaluated Spearman's $\rho$ and directional agreement, defined as the proportion of gene–protein pairs whose effect product was positive. Zero effects were not concordant. Development and test populations were examined separately.

For random-panel and random-mapping tests, upper-tail empirical p-values followed the plus-one convention, $(1 + \#\{T_b \geq T_{\text{observed}}\})/(B + 1)$ [7], accounting for numerical ties where applicable. BH correction for random panels was conducted separately by approach, background universe, comparator and nomination role (primary or matched-only). For mapping tests, correction was across six cell-types separately for each gene population, participant partition (development or test) and statistic ($\rho$ or directional agreement). Mapping results, primary competitive benchmarks and DEG-background sensitivity results are provided in Supplementary Data 1, 2 and 6, respectively.

### S7. Cell-reference and ROSMAP comparisons

To evaluate cell-type specificity, we restricted a panel to genes with finite effects in all six MSSM references, holding the gene set and plasma effect vector constant. At least five genes and nonconstant vectors were required. The specificity margin was the correlation with the nominated cell-type minus the highest correlation among the other five. In each shared participant-bootstrap draw (S5), we refitted plasma effects, recalculated all six correlations and reselected the strongest alternative, retaining ties within $10^{-12}$. The resulting CI was pointwise. We also compared the RNA references directly by correlating their RNA effects on the same genes.

We obtained ROSMAP group-4-versus-group-1 differential expression tables from the Mathys laboratory repository (commit `28388f829be6affa1578e56fa09c4be8cd273817`). Group 4 comprised donors with pathological AD and AD dementia, whereas group 1 comprised donors without pathological AD or cognitive impairment. The source study used donor pseudobulk muscat/edgeR models adjusting for age, postmortem interval, sex and ten RUVr factors [8]. Both the published ROSMAP and MSSM coefficients were on the log2 scale, with positive values indicating higher expression in the disease group. Diagnostic contrasts and covariates differed.

We matched genes in the six broad cell-types by exact approved symbols or unambiguous previous HGNC symbols and retained all available tested-gene effects. MSSM- and ROSMAP-based correlations were calculated on the same panel genes covered by ROSMAP, requiring at least three genes and nonconstant vectors. Coverage was the number of covered genes divided by the frozen panel size. In each shared participant-bootstrap draw, we correlated refitted plasma effects with both fixed RNA references on the same genes and calculated their difference before deriving its percentile CI. We did not calculate p-values for these differences. Intervals quantify plasma sampling uncertainty only.

Figure 2C reports the across-panel Spearman correlation ($r_s$) between MSSM- and ROSMAP-based correlations across 18 configurations per approach. Cell-reference evaluations and specificity margins are provided in Supplementary Figure S2 and Supplementary Data 6.

### S8. LOCO evaluation and comparative protein nomination

In each LOCO rotation, we repeated assay selection, protein ranking, five-fold cross-validation, parent-size selection and optimization using six cohorts. We inherited the three nominated subset sizes from pooled development but reselected parent size and protein membership. LOCO therefore evaluates the reproducibility of the selection procedure rather than a single frozen panel. Bootstrap intervals were calculated using participants in the held-out cohort (S5); the discovery populations overlapped across rotations.

For each approach, the 18 cell-type/subset-size slots per rotation each contributed weight one. If $m$ configurations tied within a slot, each received weight $1/m$. The 252 slots across both approaches comprised 280 configurations. Parent, starting, optimized and conventional plasma top-$k$ sets were matched by rotation, approach, cell-type and nominated size. Conventional top-$k$ sets were drawn from the broad RNA-matched plasma ranking by absolute standardized development AD effect, not from the selected parent. Starting subsets were obtained from the pre-optimization memberships or accepted-exchange records.

Nomination frequencies were calculated as weighted inclusions divided by all 126 slots per approach, including slots in which a protein was unavailable for selection. Each gene was counted once per configuration. Among the 234 genes represented in pooled primary panels, we identified the ten most frequently nominated after optimization under each approach, resolving cutoff ties alphabetically. The union comprised 16 proteins, ordered by combined nomination frequency and then gene symbol. Row-label colors in Figure 3B indicate membership in the two top-ten lists rather than exclusive nomination by either approach (Supplementary Data 3).

The union of parent, starting, optimized and top-$k$ sets comprised 825 gene–assay identities representing 819 genes. Six genes, including NPTXR, had multiple assay identities across rotations; assay-specific and gene-level frequencies are provided separately. Parent inclusion frequency was weighted parent inclusion divided by 126. Conditional retention was weighted optimized inclusion divided by weighted parent inclusion and was undefined when the latter was zero. Differences between starting and top-$k$, optimized and starting, and optimized and top-$k$ frequencies are reported in percentage points. The first comparison captures the combined contribution of eligibility, parent construction and initialization. Cohort recurrence was the number of rotations nominating a protein under each strategy. Configuration-level membership and cohort- and cell-type-stratified frequencies are provided in Supplementary Data 6; parent inclusion, conditional retention and approach-specific frequencies are presented in Supplementary Figures S7 and S11. No inferential tests were performed on nomination frequencies.

### S9. Individual protein and paired-biofluid characterization

For individual-cohort protein analyses, we evaluated selected assays, handled missing measurements separately for each assay and adjusted for age, sex and plate. Models adjusting only for age and sex were examined in a sensitivity analysis. Different assays nominated for the same gene in different training partitions were evaluated separately. Cohort-specific effects for cohorts contributing to panel discovery are distinguished from held-out LOCO evaluations.

For paired CSF–plasma analyses in cohort Q, we required unique participant and recorded-visit matches, consistent diagnosis and sex, age differences of no more than one year, eligible measurements and no known discrepancies in collection dates. Unknown dates were permitted, so a visit match did not establish simultaneous collection. The initial paired population comprised 443 participants (253 AD and 190 controls), with complete measurements for the displayed proteins in both biofluids. Four participants met the nuisance-leverage exclusion criterion ($\geq 1 - 10^{-8}$) during iterative fitting of the model adjusted for age, sex and both compartment-specific plate sets, leaving 439 participants (251 AD and 188 controls). The age-and-sex-only model included all 443 participants.

For each protein, we estimated AD coefficients separately in CSF and plasma using the same paired participants and divided them by the abundance SD in the corresponding biofluid and analysis population. To evaluate within-participant coupling, we calculated raw Spearman correlations and correlations between residuals of ranked CSF and plasma abundances. The latter adjusted ranks for age ranks, sex and both compartment-specific plate sets, additionally adjusting for diagnosis when combining AD and control participants. Ranks were recalculated after model-support exclusions. Adjusted coupling therefore represents the correlation of residualized ranks, not adjusted log abundances. Rank associations were tested using rank regression of one biofluid's protein abundance ranks on the other's, with HC3 standard errors and $t$ inference.

We primarily evaluated panels discovered with cohort Q excluded to test whether nominated proteins exhibited stronger CSF–plasma coupling than similarly AD-associated plasma proteins. The panel statistic was the mean signed protein-level partial-rank correlation in Q. The broad comparison universe comprised proteins with finite Q coupling estimates and eligible six-cohort development effects; an approach-specific background was also examined. In each of 9,999 draws, we sampled distinct proteins within up to 20 quantile bins of absolute standardized development plasma AD effect, matching panel size and bin counts. Nominated proteins remained eligible for sampling. Conventional top-$k$ comparators used the same development ranking and comparison universe. For tied configurations, we averaged their statistics and corresponding matched-draw statistics before inference. Upper-tail empirical tests used the plus-one convention, with BH correction across 36 slots separately by discovery context, diagnosis group and background. Analyses of pooled-discovery panels and diagnosis-stratified subsets were secondary. The 2.5th–97.5th percentiles of random-set statistics represent a matched reference range. We also compared protein-level coupling with nomination frequency and published brain–plasma bicorrelation without inferential tests. These statistics measure mean protein-level coupling rather than correlations between participant-level panel scores and do not establish CNS origin or blood–brain barrier transport.

Figure 3C displays pooled-test plasma effects standardized using development abundance SDs and Q effects standardized within each biofluid in the paired population. For the four proteins with the highest combined nomination frequency, we examined age-, sex- and plate-adjusted cohort-specific effects and HC3/$t$ 95% CIs, including cohorts that contributed to discovery (Supplementary Figure S8; Supplementary Data 6). CSF–plasma coupling benchmarks and scatterplots are presented in Supplementary Figure S10.

### S10. Published phenotype evidence and protein-set comparisons

**Published populations and models.** We used published SomaScan associations with AD-related phenotypes from Afshar et al. [9]. The amyloidosis meta-analysis combined amyloid PET SUVR in Bio-Hermes, plasma p-tau217 in Emory GADRC, a composite plaque measure in ROSMAP and CSF total-tau/A$\beta$42 in Emory Other. Cognition was assessed using MMSE in Bio-Hermes and Emory GADRC, MoCA in Emory Other and global cognition in ROSMAP. The authors selected age, sex and race as covariates based on associations with the corresponding trait at nominal $p < 0.05$; race was omitted in the predominantly white ROSMAP analysis. Continuous traits were transformed and analyzed using linear models. Cohort-specific association $Z$ statistics were combined using sample-size weights and BH corrected. APOE $\varepsilon4$ was additionally included in the APOE-adjusted amyloid analysis.

The ROSMAP neuropathology analyses included white participants whose plasma samples were collected within three years of death (215 participants in the reported subset). AT8 is an immunohistochemical measure of phosphorylated-tau tangles distinct from the silver-stain NFT measure; it was treated as continuous and inverse-normal transformed. The published workbook also supplied Braak-stage coefficients and p-values, although its model family was not specified in the article. Positive statistics indicate greater amyloid burden, more AT8 tangles, higher Braak stage or better cognition. Afshar et al. also reported biweight midcorrelations (bicorrelations) between SomaScan plasma and mass-spectrometry brain protein measurements in paired participants. We could not establish participant-level independence between these phenotype data, GNPC and our brain RNA references.

**Workbook extraction and matching.** From Afshar et al.'s supplementary workbook (DOI: `10.1038/s43587-025-00965-4`), we extracted amyloidosis meta-$Z$ and q-values (S Table 2, columns E and D), APOE-adjusted amyloidosis statistics (P and O) and cognition statistics (S Table 7, E and D). For AT8 and Braak stage, we extracted p-values and coefficients from S Table 8 (columns M/N and S/T, respectively). Published brain–plasma bicorrelations and sample counts were obtained from S Table 5 (P and C). Target labels were in column B; data began at row 6 in S Tables 2, 7 and 8 and row 5 in S Table 5. Source rows and matching decisions were recorded for each eligible frozen pooled assay.

Assay matching required agreement in gene symbol and UniProt accession, preferring a unique exact assay-sequence match. When an explicit sequence identifier was unavailable, a unique gene/UniProt match without an explicit sequence conflict was accepted as sequence-unverified. Ambiguous matches, multiple candidates and explicit sequence conflicts were excluded. Target matching does not establish identical aptamer specificity. Among the 234 pooled-nominated proteins, 21 had exact-sequence matches and 213 had unique sequence-unverified matches in the phenotype tables. The paired brain–plasma table was matched separately. Unmatched or missing statistics remained unavailable.

We used published meta-$Z$ values for amyloidosis and cognition. For AT8 and Braak stage, we derived signed normal-equivalent $Z$ statistics from the published coefficient $\widehat{\beta}$ and two-sided p-value:

$$Z = \mathrm{sign}(\widehat{\beta})\{-\Phi^{-1}(p/2)\}.$$

Here, $\Phi^{-1}$ is the inverse standard normal cumulative distribution function. This calculation required a finite coefficient and $0 < p \leq 1$. Zero or underflowed p-values and missing coefficients yielded missing $Z$; a zero coefficient received a sign of zero. $Z$ statistics reflect both association magnitude and statistical uncertainty, rather than a common biological effect scale.

**Protein-level effects and significance markers.** Figure 3C displays the 16 recurrent proteins selected by nomination frequency (Figure 3B; S8), without considering their phenotype associations. Pooled-test plasma coefficients were divided by development abundance SDs, whereas Q effects were divided by compartment-specific SDs among the 439 paired participants. MSSM RNA log2FCs were annotated with asterisks for within-cell-type edgeR BH FDR $< 0.05$, without requiring RADC concordance. Charcoal outlines denote inclusion in at least one pooled optimized panel for the indicated cell-type under either approach.

Pooled plasma p-values were BH corrected across 4,996 frozen test assays; Q p-values were corrected across 5,037 collected assays within each compartment and model, including secondary contexts. For amyloidosis, APOE-adjusted amyloidosis and cognition, we used published q-values. For AT8 and Braak stage, we applied BH correction separately across 7,287 valid published assay p-values per phenotype before restriction to GNPC matches. Thus, significance markers reflect the respective full testing families. All effects were displayed in their native orientation, with missing measurements distinguished from effects close to zero.

**Matched-background strength tests.** To examine whether nominated proteins exhibited stronger published associations than similarly AD-associated plasma proteins, we evaluated panel mean absolute $Z$ for four phenotypes: amyloidosis, cognition, AT8 tangles and Braak stage. For panel $P$ and phenotype $t$, let $P_t$ denote the members with an accepted match and finite $Z$. We calculated

$$T(P,t) = |P_t|^{-1} \sum_{g \in P_t} |Z_{g,t}|,$$

requiring $|P_t| \geq 5$. For each phenotype, the broad background comprised proteins with available phenotype statistics and finite AD-association strength in the pooled development assay inventory. In an approach-specific sensitivity analysis, we intersected this background with the corresponding cell-type candidate pool and reassessed coverage. Background eligibility was independent of published significance and effect direction.

Within each background, we divided absolute standardized development plasma AD effects into up to 20 quantile bins, collapsing duplicate cut points. In each of 9,999 draws, we sampled distinct proteins uniformly within bins, matching the covered panel's bin counts. Nominated proteins were eligible for sampling and sets could recur across draws. Infeasible matches remained unavailable. We calculated the observed $T$ minus the median random-set statistic, with upper-tail empirical p-values $(1 + \#\{T_b \geq T - 10^{-12}\})/10000$ and percentiles assigning half weight to numerical ties. BH correction comprised 144 planned panel–phenotype tests separately for each background. All 144 full-panel broad-background tests were estimable. Overlapping panel slots were not treated as independent observations for inference on their mean or median.

To examine the contribution of recurrent proteins SPC25 and LRRN1, we repeated the matched-background comparisons excluding SPC25, LRRN1 or both from the panels and sampling universes. Quantile bins and matched sets were constructed separately for each exclusion scenario, maintaining the matching procedure and minimum coverage of five proteins. Each exclusion/background combination had a separate 144-test correction family.

**Starting-subset and top-$k$ comparisons.** We compared optimized panels with their starting subsets and conventional plasma top-$k$ sets to assess differences in published phenotype-association strength. Starting subsets were identified by reversing accepted exchanges from full-development optimization. Conventional top-$k$ sets were the proteins with the largest absolute standardized development plasma AD effects within the broad cell-type RNA-matched universe; their membership could therefore differ between cell-types for the same $k$. These sets are distinct from the optimized same-$H/k$ blood-first comparators.

For each phenotype, optimized, starting and top-$k$ sets required equal numbers of covered proteins (at least five per set), but not identical covered genes. Differences were calculated as $T(\text{optimized},t) - T(\text{comparator},t)$. Comparisons with missing or unequal coverage were unavailable. Each of the 36 primary pooled configurations contributed weight one. The displayed $n$ denotes the number of eligible slots out of 18 per approach. Differences within $10^{-12}$ of zero were counted as ties. We did not conduct paired significance tests across overlapping panel slots.

**Directional alignment and paired brain–plasma coupling.** We also examined whether published associations were oriented in the direction of plasma AD effects by averaging $\text{sign}(\beta_{g,\text{development}})Z_{g,t}^{\text{disease}}$ across covered proteins. Cognition $Z$ was reversed so that positive disease-oriented statistics indicated greater pathology or worse cognition. The protein heatmap retained the published orientations. Positive aligned values indicate agreement between the development plasma AD-effect direction and greater pathology or worse cognition. We used the same matching and coverage rules and separate 144-test correction families for each background. We also compared absolute amyloidosis $Z$ before and after APOE adjustment without inferential testing.

We evaluated published brain–plasma protein coupling by calculating the mean signed bicorrelation across covered panel proteins. Exact-sequence matches and all accepted target matches were evaluated separately, requiring at least five covered proteins. Eleven of 36 primary panels were eligible for exact-sequence tests and 35 for broader-target tests. Matched-background comparisons used 9,999 draws with the same coverage and development-strength matching procedures; comparisons with conventional top-$k$ sets required equal covered-protein counts. BH correction included 36 planned slots per matching tier, including unavailable tests. These analyses measure paired protein–protein coupling rather than RNA–plasma disease-effect correspondence.

Protein-level characterization is provided in Supplementary Data 3. Published phenotype-strength analyses, exclusion sensitivities, comparator results, APOE-adjustment comparisons, directional alignment and published coupling are presented in Supplementary Figures S3–S6 and Supplementary Data 6. The five-protein and equal-coverage requirements above apply to published protein associations; phenotype-associated RNA correspondence uses separate eligibility criteria (S11–S12).

### S11. Neuropathology- and cognition-associated RNA correspondence

**Published RNA coefficients and phenotype orientation.** We used continuous-phenotype RNA coefficients from Mathys et al.'s prefrontal cortex atlas of 427 ROSMAP participants [8], obtained from repository commit `28388f829be6affa1578e56fa09c4be8cd273817`. In the published muscat analysis, genes with more than one count in at least ten cells were retained, counts were summed by donor and cell population, and edgeR models were fitted with phenotype, age at death and postmortem interval. These models differ from the group-based AD contrast in S7. We used published signed `logFC` estimates for all tested genes regardless of significance; the coefficients are associations with continuous phenotypes, not AD-versus-control log2FCs. The result tables did not specify all predictor transformations or contrast-specific donor counts, so we did not assume a common per-SD scale or $n = 427$ for all coefficients. The six phenotypes and their orientations are described in Table S2.

Table S2: Primary ROSMAP phenotype references. RNA coefficients for cognition were reversed before correspondence analysis.

| Published variable | Biological measurement | Sign used |
| --- | --- | --- |
| `amyloid` | Overall cerebral amyloid burden | Native |
| `tangles` | AT8-immunostained phosphorylated-tau tangle density | Native |
| `nft` | Silver-stained neurofibrillary tangle burden | Native |
| `gpath` | Composite global AD pathology, incorporating plaque and tangle burden | Native |
| `cogn_global_lv` | Global cognition proximate to death, based on 17 cognitive tests; higher native scores indicate better cognition | Reversed |
| `cogng_random_slope` | Longitudinal rate of global cognitive change; higher native slopes indicate better preserved cognition | Reversed |

We evaluated the four available broad glial signatures: astrocytes, microglia, oligodendrocytes and OPCs. As broad excitatory and inhibitory neuronal phenotype coefficients were unavailable, we examined neuronal and glial subtype signatures separately, without averaging subtype estimates to construct broader signatures. Subtype correlations required at least five finite pairs and nonconstant vectors and were corrected within their respective testing families (Supplementary Data 7).

**Frozen-panel correspondence and coverage.** For each frozen panel, we recalculated $\rho$ between phenotype-associated RNA coefficients and held-out GNPC AD-versus-control plasma effects, retaining assay identities and membership. We matched exact gene symbols and excluded ambiguous duplicates and unavailable effects. Each set in Figure 4 required at least eight finite gene–protein pairs *and* coverage of at least 85% of its full membership, with nonconstant RNA and plasma effects. Spearman's correlation used the available pairs; missing effects were not imputed. Figure 4 uses pooled-test plasma effects rather than direct plasma associations with the six phenotypes.

**Participant uncertainty and aggregation.** We used 1,999 shared resamples of the 848 model-supported pooled-test participants (228 AD, 620 controls), sampled with replacement within cohort and diagnosis strata, preserving stratum sizes. In each draw, plasma AD coefficients were refitted using the model and estimability criteria in S3. RNA effects, membership, assay identities, gene sets and eligibility were held fixed. Intervals thus quantify plasma sampling uncertainty conditional on the selected panels and RNA estimates.

Within each cell-type, approach and phenotype, we calculated the configuration-weighted median $\rho$, with fractional weights for tied configurations. At exactly half the cumulative weight, we averaged the corresponding sorted value and the next value. For Figure 4B, the median of these phenotype-specific medians gave equal weight to each represented phenotype. We repeated the complete aggregation in every shared draw using fixed eligible evaluations. The point estimate was calculated from observed correlations. A missing constituent invalidated an aggregate draw; at least 1,900 valid draws were required. All main aggregates had 1,999 valid draws. The 95% percentile CIs used the 2.5th and 97.5th percentiles with linear interpolation (R quantile type 7).

For approximate two-sided centered-bootstrap tests, we compared $|T_{\text{observed}}|$ with $|T_b^* - T_{\text{observed}}|$, where $T_b^*$ is the statistic in bootstrap draw $b$:

$$p = \frac{1 + \#\{|T_b^* - T_{\text{observed}}| \geq |T_{\text{observed}}| - 10^{-12}\}}{B_{\text{valid}} + 1}.$$

The bootstrap distribution was centered for hypothesis testing but not for percentile CIs. The minimum of 1,900 valid draws applied to phenotype and cross-disease inference; the frozen-panel evaluation in S5 required 99% valid draws. Pointwise CIs, adjusted bootstrap p-values and matched-background tests are reported separately.

**Matched protein backgrounds and joint evidence.** For each RNA reference, the background comprised proteins with finite RNA and held-out plasma effects in the development assay inventory. Absolute standardized development plasma AD effects were divided into up to 20 quantile bins, merging duplicate cut points. Each of 9,999 random sets matched the covered panel's size and bin counts; proteins were sampled without replacement within each draw and could recur across draws. Matching did not consider RNA significance, effect direction or published protein–phenotype associations. All 9,999 random correlations had to be finite for the upper-tail empirical test, $(1 + \#\{\rho_b \geq \rho_{\text{observed}}\})/10000$; infeasible matches remained unavailable. Correction families included both approaches and all three panel types within each reference-resolution tier.

Figure 4B reports the proportion of eligible optimized panel–phenotype evaluations with both a pointwise participant-bootstrap CI entirely above zero and matched-background BH $q < 0.05$. The CI measures sampling uncertainty, whereas the background test assesses whether correspondence exceeds that of similarly AD-associated random proteins. This joint criterion differs from positive correspondence based on an adjusted centered-bootstrap p-value alone. Differences between proportions were not tested as independent observations. Testing families included the full sets of eligible comparisons (Supplementary Data 4 and 7).

**Individual microglial protein characterization.** For the six pooled optimized microglial panels, we examined held-out plasma AD effects, MSSM microglial RNA log2FCs and ROSMAP phenotype-associated RNA effects. Each was ranked within the panel in ascending signed-effect order, averaging tied ranks. Cognition was oriented toward worse cognition or greater decline; native coefficients are also provided. In a post-selection omission analysis, we removed each covered gene–protein pair individually and recalculated Spearman's correlation, including ranks, across the remaining pairs, without re-estimating molecular effects or repeating selection. Omission differences were the correlation after removal minus the full-panel correlation. Missing RNA effects and their omission results were unavailable. We applied no additional post-omission coverage filter; all evaluable omissions retained at least nine pairs, at least 90% of panel membership and nonconstant vectors. The 36 original panel–phenotype correlations were reproduced within $10^{-12}$. This tolerance was not applied to classify omission differences as unchanged, and no confidence intervals or significance tests were calculated (Supplementary Data 6).

### S12. Phenotype-correspondence comparisons with alternative selection

To assess the contribution of optimization and of the overall selection procedure, we compared each optimized panel's phenotype correspondence with its starting subset and a conventional plasma top-$k$ set ranked by absolute standardized development plasma AD effect in the broad RNA-matched universe. Both comparators used the same nominal subset size and frozen assay definitions.

Eligibility was assessed separately for each set, requiring at least eight finite pairs *and* 85% membership coverage, with nonconstant RNA and plasma effects. The number of covered genes could differ. For each eligible comparison, we subtracted comparator $\rho$ from optimized-panel $\rho$ using the available genes in each set. Differences were summarized by configuration-weighted medians within each phenotype and then the median across represented phenotypes. Positive differences favor optimization. We repeated subtraction and aggregation in each shared participant-bootstrap draw, using fixed eligible evaluations, then calculated percentile CIs and centered-bootstrap p-values as in S11.

The 288 individual comparisons comprised one correction family across both comparators, and the 16 nested broad-glial aggregates comprised a separate family across cell-types, approaches and comparators. BH and Benjamini–Yekutieli (BY) adjustments, eligibility counts, coverage, observed aggregates and bootstrap medians are provided in Supplementary Data 4.

### S13. Cross-disease RNA–plasma and RNA–RNA correspondence

**Disease RNA references.** We used MSSM and Mathys ROSMAP group-4-versus-group-1 AD effects (S1 and S7). RADC comparisons are provided in the supplement because RADC supplied directional support for brain-first eligibility and shares donors with the Mathys resource.

Menon et al.'s atlas sampled five brain regions from 80 PD donors and 21 controls in the Arizona Study of Aging and Neurodegenerative Disorders [10]. We analyzed cingulate cortex (CING) and middle temporal gyrus (MTG) separately using the complete RNA dataset (CELLxGENE version `02e1d36f-3019-49c9-aa3d-3a7df7ae9fd8`). We retained deposited annotations and nuclei with more than 500 UMIs and less than 5% mitochondrial counts without additional doublet detection. Astrocytes, glutamatergic neurons, microglia, oligodendrocytes and oligodendrocyte precursor cells were mapped to their corresponding populations. Inhibitory neurons combined lamp5, VIP, sst, pvalb and pvalb chandelier GABAergic interneurons before donor aggregation. Generic GABAergic neurons, medium spiny neurons, perivascular macrophages and other unmapped populations were excluded.

Donors were at least 60 years old based on available age bands, had recorded sex and contributed at least 50 retained nuclei and a nonempty pseudobulk library in the corresponding region and cell-type. Each fit required at least five donors per group and ten residual degrees of freedom. We applied the gene filtering, TMM normalization and robust edgeR quasi-likelihood procedures described in S1, testing the PD indicator with age-band and sex adjustment where estimable. Constant or rank-deficient blocks were omitted. The ancestry field was constant or unknown; postmortem interval, RIN, biological batch and genetic ancestry were unavailable. Positive log2FCs indicated higher expression in PD; all tested genes were retained regardless of significance. Donor and gene counts are reported in Table S3.

Table S3: Donors contributing to PD differential expression analyses. Counts are region–cell-type profiles, not distinct participants across rows.

| Region | Cell-type | PD | Control | Genes tested |
|---|---|---:|---:|---:|
| MTG | Astrocyte | 79 | 18 | 14,892 |
| MTG | Excitatory | 79 | 18 | 20,249 |
| MTG | Inhibitory | 77 | 16 | 15,429 |
| MTG | Microglia | 79 | 17 | 11,551 |
| MTG | Oligodendrocyte | 80 | 17 | 15,553 |
| MTG | OPC | 79 | 18 | 11,369 |
| CING | Astrocyte | 80 | 18 | 15,345 |
| CING | Excitatory | 80 | 18 | 20,104 |
| CING | Inhibitory | 78 | 15 | 16,115 |
| CING | Microglia | 80 | 18 | 12,352 |
| CING | Oligodendrocyte | 79 | 18 | 15,973 |
| CING | OPC | 78 | 18 | 11,807 |

For sporadic ALS and FTLD, we used signed `logFC` coefficients from Pineda et al.'s BA9/DLPFC tables [11]: `4_5_deg_res_BA9_SALS.xlsx`, `6_5_deg_res_BA9_SALS.xlsx`, `4_7_deg_res_BA9_SFTLD.xlsx` and `6_7_deg_res_BA9_SFTLD.xlsx`. We used the broad neuronal worksheets `Ex` and `In` and glial worksheets `Glia.Micro`, `Glia.Oligo`, `Glia.OPC`, `Glia.Astro.GFAP-pos` and `Glia.Astro.GFAP-neg`, retaining the two astrocyte populations separately. The published analysis averaged normalized log2 expression by donor and used limma with surrogate-variable adjustment, requiring at least 20 cells per donor, at least four disease and four control donors, and gene expression in at least 10% of cells. The exact covariate/contrast matrix and surrogate-variable count were not provided for each fit. We retained all available tested coefficients regardless of significance.

Across RNA references, we harmonized version-stripped Ensembl identifiers and approved or unambiguous previous HGNC symbols, excluding ambiguous duplicates. Frozen assay identities were retained and missing RNA coefficients were not imputed.

**Absolute correspondence, preference and comparators.** All correlations used held-out GNPC AD-versus-control plasma effects, irrespective of the RNA-reference disease. Each absolute correlation required at least eight finite gene–protein pairs *and* 70% coverage of frozen panel membership, with nonconstant RNA and plasma vectors. Coverage was assessed separately for each reference.

For each AD/non-AD reference pair, we required finite effects in both RNA references and the plasma vector on the same genes, applying the same coverage and nonconstancy criteria. We calculated $\Delta\rho = \rho(\text{AD RNA}, \text{AD plasma}) - \rho(\text{non-AD RNA}, \text{AD plasma})$. Positive differences indicate preferential AD correspondence and negative differences favor the non-AD reference. Intersections were calculated separately for each reference pair, not across all diseases. ROSMAP was the primary AD reference because its coefficients were not used for optimization. PD regions and Pineda astrocyte subtypes were examined separately.

For pooled evaluations, we used the 1,999 shared participant-bootstrap coefficient draws in S11 to recalculate both correlations and their difference, holding RNA effects and memberships fixed. Slot-weighted midpoint medians were calculated in each draw, without aggregating across regions or diseases. All required constituents had to be finite, with at least 1,900 valid aggregate draws. Percentile CIs and centered-bootstrap tests followed S11. Multiple-testing families included AD/PD and ALS/FTLD references (S14). Given restricted coverage, ALS/FTLD results are presented in Supplementary Figure S9 and Supplementary Data 7.

Starting subsets and conventional plasma top-$k$ sets were evaluated using the same eight-pair and 70% coverage criteria. Comparisons of their AD-preference margins with optimized panels additionally required equal covered counts within each comparator pair, without requiring identical protein membership. For each strategy, its two disease correlations were calculated on identical covered genes. Differences in preference were recalculated in shared draws before aggregation. We also examined correspondence in the seven LOCO rotations, using their respective frozen memberships and held-out AD plasma effects. Available LOCO bootstrap statistics supported uncertainty estimates for selected optimized MSSM and ROSMAP absolute correlations after verifying assay identities and correlation estimates. LOCO non-AD correlations, preference and comparator differences are reported as point estimates with coverage because shared assay-level coefficient draws were unavailable (Supplementary Data 7).

**RNA–RNA correspondence.** We calculated Spearman correlations between ROSMAP AD and each non-AD RNA reference using the same gene intersections as the AD-preference comparisons. MSSM was also evaluated as an AD reference; RADC was not included in RNA–RNA analyses. Weighted medians summarized optimized configurations by cell-type, approach and reference. Comparisons with starting and top-$k$ sets required pairwise equal covered counts. We additionally evaluated all commonly tested, unambiguously mapped genes and the subset in the 4,996-gene GNPC-mappable universe, regardless of significance. Associations of RNA–RNA similarity with AD-preference margins were evaluated without inferential tests because the statistics share coefficients and panels overlap. RNA effects were fixed, so no plasma participant-bootstrap inference was performed for RNA–RNA correlations. Supplementary Data 5 provides main-figure results and gene intersections; Supplementary Data 7 provides additional universes, comparators, references and LOCO evaluations.

### S14. Statistical testing families

We applied BH [12] and, where specified, BY sensitivity adjustments [13] within statistic-specific testing families. Pointwise percentile CIs were not adjusted for multiple testing. Protein association tests, RNA-label permutations, random-protein background tests and participant-bootstrap tests address distinct hypotheses. Correction families included eligible tests beyond those displayed in the main figures. Overlapping panels were not treated as independent biological replicates.

Table S4: Inference families retained in the current supplement. Counts refer to finite tests unless stated as planned.

| Endpoint | Family | Procedure |
| --- | --- | --- |
| Brain differential expression | All tested genes per cohort/cell-type | edgeR quasi-likelihood; BH within model |
| Signed panel AD effect | 36 pooled; 252 global LOCO slots | HC3/t; primary and matched-only families separate |
| Unselected mapping | Six cell-types per universe/partition/endpoint | 9,999 RNA-label permutations; upper-tail plus-one; BH |
| Random protein correspondence | 18 primary panels per approach/universe/comparator | 9,999 random sets; upper-tail plus-one; BH |
| Pooled protein AD effects | 4,996 frozen assays | HC3/t; BH |
| Q paired protein effects | 5,037 assays per compartment/model | HC3/t; original BH |
| Published phenotype markers | Published amyloid/cognition families; 7,287 AT8 and 7,287 Braak tests | Published q for meta-Z; separate BH for AT8/Braak |
| Published mean absolute or aligned Z | 144 planned panel–phenotype tests per background/scenario | 9,999 matched sets; separate BH families |

| Endpoint | Family | Procedure |
| --- | --- | --- |
| Published brain–plasma coupling | 36 planned slots per matching tier | 9,999 matched sets; BH with planned denominator |
| Phenotype individual absolute rho | 432 broad; 4,369 finite subtype tests | Centered bootstrap; original BH/BY within tier, all panel kinds |
| Figure 4A phenotype aggregates | 48 | Centered bootstrap; BH/BY; bold denotes pointwise CI only |
| Figure 4B nested aggregates | 8 | Centered bootstrap; BH/BY exported; displayed intervals pointwise |
| Figure 4C paired differences | 288 individual; 16 nested aggregates | Separate centered-bootstrap BH/BY families across both comparators |
| Cross-disease pooled individual | 583 absolute; 777 preference; 207 advantage | Separate centered-bootstrap BH/BY families by endpoint |
| Cross-disease pooled aggregate | 294 absolute; 450 preference; 199 advantage | Separate centered-bootstrap BH/BY families; full reference set retained |
| Cross-disease LOCO absolute | 557 individual; 224 aggregate tests | Existing supported metric draws only; separate BH/BY |

RNA–RNA correlations and individual protein-omission differences are descriptive and receive no plasma-bootstrap confidence interval or significance test.

For CSF–plasma coupling (S9), BH correction was applied across 36 slots separately by discovery context, diagnosis group and background. For individual phenotype-correspondence bootstrap tests, the broad family contained 432 tests across optimized, starting and top-$k$ sets; the subtype family contained 4,369 finite tests among 4,860 requested records. Matched-background tests were corrected separately by reference-resolution tier, including both approaches and all three panel types. Figure 4 aggregate families (48 phenotype aggregates, eight nested aggregates and 16 nested comparator aggregates) and the 288 individual comparator tests were corrected separately from individual absolute-correspondence tests. Published protein phenotype-strength families are defined in S10.

Cross-disease testing families were separated by individual or aggregate resolution, absolute correspondence, AD preference or comparator advantage, and pooled or LOCO evaluation. Pooled individual families comprised 583 absolute, 777 preference and 207 comparator-advantage tests; aggregate families comprised 294, 450 and 199 tests, respectively. These families included alternative AD references, ALS/FTLD, all panel types and aggregate weighting schemes. LOCO absolute-correspondence families comprised 557 individual and 224 aggregate tests with available uncertainty estimates; LOCO preference and advantage were not tested. Complete planned, eligible and tested family counts and adjusted values are provided in Supplementary Data 5 and 7.

### S15. Reproducibility and supplementary data organization

PsychAD RNA analyses used R 4.4.2, edgeR 4.4.2, limma 3.62.2 and seed 20261004. GNPC discovery and stochastic comparisons used master seed 925 with procedure-specific streams. Frozen-panel participant-bootstrap resampling used R Mersenne–Twister, Inversion and Rejection settings with seed $925 + 1009s$, where $s = 800000 + 10000(r - 1) + b$ for rotation $r$ in the order pooled, A, C, G, I, J, Q and R and draw $b$. Pooled coefficient resampling for phenotype and cross-disease analyses used seed $925 + 100000 + b$ for draws 1–1,999. Menon edgeR fits used seed 925. Published-phenotype random comparisons used NumPy PCG64 with seed $925 + 1009s$ and analysis-specific stream identifiers.

Reproducibility records include code and input hashes, participant partitions, assay selections, nomination ties, optimization traces, frozen score parameters, eligible gene sets, random streams and test counts. Summary statistics, rather than restricted participant-level measurements, are distributed. Supplementary Data 1–5 support Figures 1–5, respectively; Supplementary Data 6 contains additional discovery, nomination, protein-characterization and omission results, and Supplementary Data 7 contains additional phenotype and cross-disease analyses. Workbooks include indices and definitions; larger configuration-level tables are provided as indexed CSV companions.
